# *Arabidopsis* TIR-NB protein TN3 mediates distal immune responsiveness

**DOI:** 10.64898/2026.12.14.773886

**Authors:** Federica Locci, Dmitry Lapin, Mitchell Sorbello, Jingqi Chen, Denis Janocha, Judith Fliegmann, Jaqueline Bautor, Sara C. Stolze, Anne Harzen, Yu Him Tang, Hirofumi Nakagami, Haitao Cui, Li Wan, Bostjan Kobe, Thorsten Nürnberger, Jane E. Parker

## Abstract

Effective plant immunity against pathogens requires local and distal defence coordination, yet how immune signals are transmitted to and perceived by distal cells remains poorly understood. We identify an *Arabidopsis* TIR-NB protein, TN3, which propagates local to distal defence as a component of the EDS1-PAD4-ADR1 signalling branch. TN3 associates with EDS1-PAD4 following immune activation and functions through its TIR encoded NADase catalytic site, despite exhibiting weak NADase activity. While TN3 is dispensable for local effector triggered immunity and early pattern triggered immune outputs, it is necessary for basal resistance limiting the spread of a filamentous oomycete pathogen and for nlp20 triggered immunity restricting virulent bacterial colonization. Moreover, TN3 contributes to pathogen resistance in distal cells by responding to mobile immune signals. This work uncovers a specialised TN3 function in plant defence relay, supporting preferential recruitment of particular TIR enzymes at different stages of the immune response for spatial defence propagation.

## Main

Plants deploy cell-surface and intracellular receptors to register pathogen attack^1^. Detection of pathogen associated molecular patterns (PAMPs) by surface pattern recognition receptors (PRRs) leads to low amplitude pattern triggered immunity (PTI), which can be disabled by virulent pathogens delivering effectors to host cells. During infection, residual ‘basal’ immunity slows pathogen growth^1,2^. Intracellular nucleotide-binding/leucine-rich repeat receptor (NLR) recognition of specific pathogen effectors induces higher amplitude effector triggered immunity (ETI) leading to strong resistance, often with localized host cell death and defence propagation to surrounding and systemic tissues^1–3^. NLRs containing Toll/interleukin-1 receptor (TIR) domains (called TNLs) confer ETI through pathogen effector-induced TNL oligomerization to form a tetramer with TIR-encoded nicotinamide adenine dinucleotide hydrolase (NADase) activity^4,5^. Other *Arabidopsis* immune responsive TNLs, as well as truncated TIR-NB (TN) and TIR-only proteins, contribute to PTI and ETI defence propagation^6–10^. The TIR-only protein *Arabidopsis* RESPONSE TO BACTERIAL TYPE III EFFECTOR PROTEIN HopBA1 (RBA1) involved in bacterial effector recognition^11^ and a small TIR-only family conserved across dicot and monocot species^8,12^ function as resistance promoting NADases^13–15^.

Pathogen induced TNL and TIR-only proteins catalyse the production of cyclic and non-cyclic ribosylated nucleotide small molecules (SMs)^15–17^. Two sets of TIR-derived non-cyclic ribosylated nucleotides: pRib-AMP/pRib-ADP and ADPr-ATP/di ADPR stimulate, respectively, ENHANCED DISEASE SUSCEPTIBILITY1-PHYTOALEXIN DEFICIENT4 (EDS1-PAD4) and EDS1-SENESCENCE ASSOCIATED GENE101 (SAG101) immune branches^18,19^. SM-bound EDS1-PAD4 and EDS1-SAG101 heterodimers promote the oligomerization of their respective co-functioning signalling (helper) NLRs ACTIVATED DISEASE RESISTANCE1 (ADR1) and N REQUIREMENT GENE1 (NRG1) to stimulate Ca^2+^ influx into cells, leading to transcriptional defence reprogramming and cell death^3^. In *Arabidopsis* and rice, the EDS1-PAD4-ADR1 (EPA) node promotes defence downstream of sensor NLRs and certain PRRs^3^ and drives resistance around ETI death foci, leading to systemic immunity^2,20^. Analyses of *Arabidopsis* PRR RLP23 mediated PTI upon recognition of the PAMP elicitor peptide nlp20 have differentiated between ‘early’ and ‘late’ phase immune outputs, both requiring EDS1-PAD4 binding of TIR-derived pRib-AMP/pRib-ADP^21,22^. Reported contributions and expression of *Arabidopsis* TNL, TN and TIR-only genes in cells distal to pathogen infection foci^7,23^ also suggest a role of TIR enzymes and their products in local to distal immune stimulation, but how plant spatial defence is orchestrated remains unclear.

Here, we identify *Arabidopsis* TN3 (AT1G66090) as an enzymatic component of EPA driven local to distal resistance propagation against pathogen attack. TN3 is not required for TNL mediated ETI, early PTI responses or basal immunity against virulent *Pseudomonas syringae* pv. *tomato* (*Pst*) bacteria. However, TN3 limits the spread of a filamentous pathogen, *Hyaloperonospora arabidopsidis* (*Hpa*) and promotes nlp20/RLP23 elicited PTI against *Pst* infection. We further establish that TN3 contributes to local to distal signal transmission, suggesting a specialized role of TN3 in *Arabidopsis* spatial immunity.

## Results

### TN3 associates with EDS1-PAD4 following immune activation

In previous immunoprecipitation/tandem mass spectrometry (IP–MS/MS) analyses of *Arabidopsis* EDS1-PAD4 and EDS1-SAG101 protein associations at 6 h after TNL (RRS1-RPS4) ETI induction^24^ or 3 h after nlp20 PAMP elicitation^21^, we detected TN3 as a specific interactor with EDS1-PAD4 in both treatments (**Extended Data Fig. 1**). TN3 was enriched with YFP-PAD4^WT^ but not with a PAD4 SM binding mutant (YFP-PAD4^R314A^)^18^ in the TNL immune response^24^ (**Extended Data Fig. 1a and b**). These observations suggested that EDS1-PAD4^R314A^ either does not induce TN3 expression, making it unavailable for interaction, or fails to associate with TN3. To test this, we performed IP-MS/MS analysis, comparing TN3 enrichment in YFP-PAD4^WT^ and YFP-PAD4^R314A^ plants following nlp20 or mock treatment at 3 h post infiltration (hpi)^21^ (**Fig. 1a, Supplementary Information 1**). Consistent with the TNL (RRS1-RPS4) ETI results^24^ (**Extended Data Fig. 1a and b**), TN3 was enriched in nlp20 elicited YFP-PAD4^WT^ but not YFP-PAD4^R314A^ or mock samples (**Fig. 1a and Extended Data Fig. 1c**). We extracted RNA from the same samples and, in addition to *TN3*, measured expression of *Arabidopsis* nlp20 responsive and/or nlp20 defence related TIR encoding genes^6,7,25^ by RT-qPCR. *TN3, TIR-only* (*TX14*; *AT2G32140*)*, TNL* (*AT3G04220*) and *RMG1^TNL^* (*AT4G11170*) were strongly induced by nlp20 at 3 hpi in YFP-PAD4^WT^ but not PAD4^R314A^ plants (**Fig. 1b**). Therefore, up-regulation of these genes requires functional EDS1-PAD4. Signalling TNLs *SADR1* and *SADR1-P1*^7^ were weakly induced at 3 hpi and their expression was unaffected by the PAD4^R314A^ mutation (**Fig. 1b**). Of the EDS1-PAD4 dependent transcriptionally induced TIR domain genes (**Fig. 1b**), only TN3 was enriched following PAD4 immunoprecipitation (**Supplementary Information 1**), suggesting that nlp20 activated EDS1-PAD4 selectively associates with available TN3 protein at this PTI time point.

**Figure 1.**
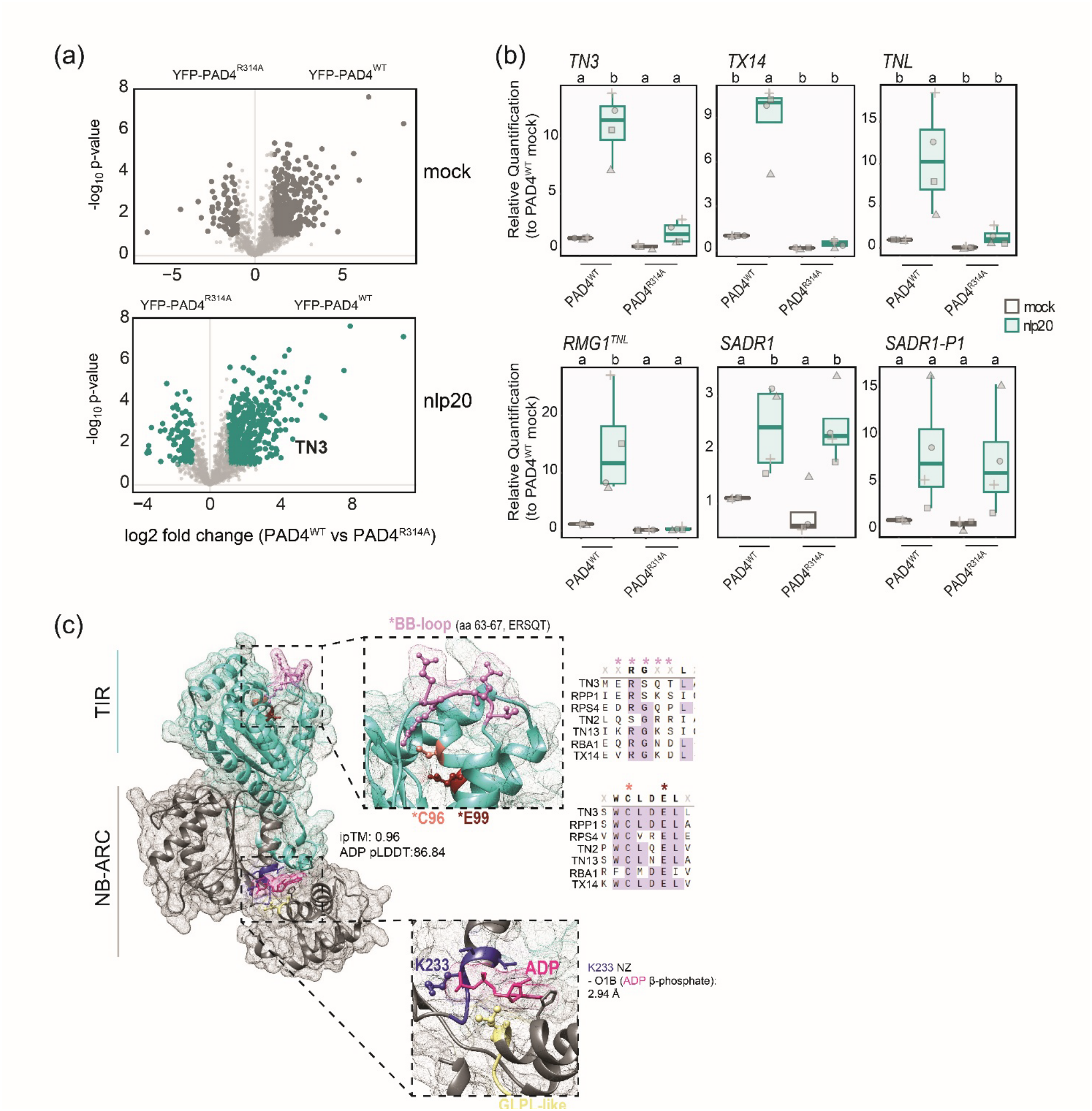
TN3 immuno-precipitates in *Arabidopsis* with PAD4^WT^, but not SAG101 or PAD4 EP-domain mutant (PAD4^R314A^). **(a)** Volcano plots show normalized abundances of proteins detected by MS after IP of YFP–PAD4^WT^ and YFP-PAD4^R314A^ from total protein extracts of 4.5-week-old leaves of YFP-PAD4^WT^ and YFP-PAD4^R314A^, syringe-infiltrated with mock (DMSO) or nlp20 (0.5 µM). Protein samples were collected and analysed at 3 hours post infiltration (hpi). The dark grey (mock) and teal (nlp20) dots indicate enriched proteins (|log_2_(YFP-PAD4^WT^/ YFP-PAD4^R314A^| ≥ 1, using a permutation-based FDR of cut-off 0.05. **(b)** Induction of *TN3* and other TIR-encoding genes in YFP-PAD4^WT^ and YFP-PAD4^R314A^ plants with the nlp20 trigger. *TN3, TX14, TNL, RMG1^TNL^, SADR1* and *SADR1-P1* transcript levels were determined by RT-qPCR at 3 h after mock (DMSO) or nlp20 (0.5 µM) treatment. Relative expression was normalized to *UBQ5* and set to YFP-PAD4^WT^ mock samples. Bars indicate mean expression ± s.e.m. (n=4 biological replicates, with 3 technical replicates each, from 4 independent experiments). Different letters indicate statistically significant differences determined by one-way ANOVA followed by Tukey’s HSD test (p=0.05). Datapoints with the same shape are from one independent experiment. **(c)** TN3 model bound with ADP from AlphaFold Server (https://alphafoldserver.com). UCSF Chimera software (https://www.rbvi.ucsf.edu/chimera) was used to display the obtained structure. TN3 TIR (aa 1-220) and NB-ARC (aa 221-429) domains are shown in turquoise and dark grey, respectively. *Upper panel*: zoom-in into the TIR domain containing the conserved C96 and E99 residues (in orange and red, respectively) and BB-loop (E63, R64, S65, Q66, T67, in pink), identified by MAFFT alignment with protein sequences of: full length TNLs Ws-RPP1 and RPS4, TNs TN2 and TN13, TIR-onlys RBA1 and TX14. *Bottom panel:* zoom-in into the NB-ARC domain containing the canonical P-loop/Walker-A domain (in blue), highlighting the conserved K233 residue, and the GLPL-like region (in yellow), required for ADP catalyses and stabilization of ADP-bound state. The ADP molecule is shown in magenta. ipTM: interface predicted template modelling, pLDDT: predicted local distance difference test.

The TIR amino acid sequence of TN3 has conserved catalytic residues for NADase (E99) and 2′,3′-cAMP/cGMP cyclic synthase (C96) activities^26–28^ (**Fig. 1c, Supplementary Information 2**). Also, the TN3 nucleotide-binding (NB) domain has conserved ADP/ATP binding and exchange (P-loop, Walker B and GLPL-like) motifs^29,30^. However, TN3 deviates from the canonical NB-ADAPTOR SHARED BY APAF-1, R PROTEINS, AND CED-4 (ARC) architecture of most TNLs by lacking a recognizable MHD motif, which is typically located within the ARC2 subdomain and contributes to nucleotide dependent conformational regulation^29^ (**Fig. 1c, Supplementary Information 2).** Deviations from the canonical NB-ARC architecture are found in other TN proteins, some of which have immune functions^10,31,32^. AlphaFold 3 (AF3) analysis predicted TN3 ADP binding at the NB pocket with high confidence, with the phosphate of ADP coordinated by a canonical P-loop and its adenosine/ribose portion extending towards the GLPL-like region (**Fig. 1c**). These data suggest that TN3 is a functional TIR enzyme potentially regulated by its NB domain.

We performed a phylogenetic analysis to determine the distribution of TN3 across diverse plant species, as done previously to categorize plant TIR domain protein types^12^. This analysis showed that TN3 homologues are restricted to the order Brassicales where they form a distinct clade and that TN3 is a single-copy gene in *Arabidopsis* and closely related species (**Extended Data Fig. 2a, b**). Therefore, TN3 might fulfil a lineage specific immune function.

### TN3 is a NADase displaying weak catalytic activity

Next, we investigated the predicted TN3 TIR catalytic activity. Overexpression of TN3 or its TIR domain elicited *EDS1* dependent cell death^17,33^. Here, transiently expressed TN3-YFP induced cell death to a similar level as effector XopQ activated TNL RECOGNITION OF XOPQ1 (ROQ1) in *Nb* wildtype and *pad4*, but not *eds1a* or *sag101ab* mutants (**Extended Data Fig. 3a, b**). This observation is consistent with TIR signalling via ADPr-ATP/di-ADPR SM activation of the EDS1-SAG101-NRG1 branch in *Nb*^19,34^. The TN3^E99A^-YFP, but not TN3^C96A^-YFP variants, failed to induce cell death, although these proteins had similar accumulation and nucleo-cytoplasmic localizations as TN3^WT^-YFP (**Fig. 2a** and **Extended Data Fig. 3c, d**). Therefore, TN3 depends on its NADase catalytic site to promote *Nb* cell death.

**Figure 2.**
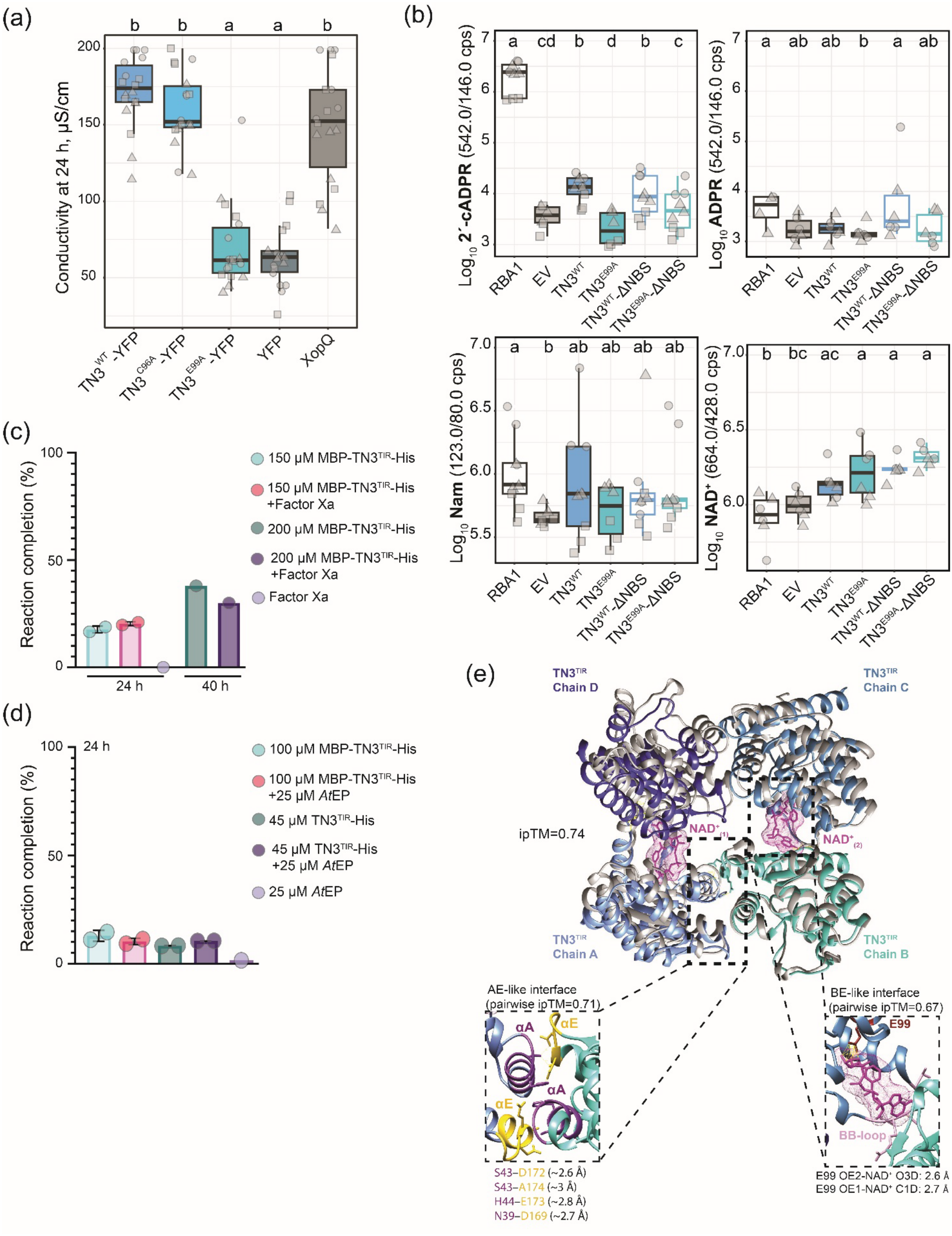
TN3 induces cell death in *Nb* in an E99-dependent manner, despite showing a weak NADase activity. **(a)** Electrolyte quantification (ion leakage) assay as a measure of TN3-mediated cell death in *N. benthamiana*. 5-week-old WT plants at 3 days after infiltration of Agrobacteria expressing 35S::TN3^WT^-YFP (TN3^WT^-YFP), 35S::*At*TN3^C96A^-YFP (TN3^C96A^-YFP), 35S::*At*TN3^E99A^-YFP (TN3^E99A^-YFP), YFP (as a negative control) and XopQ (as a positive control). Higher electrical conductivity in the solution indicates greater membrane permeability, i.e. greater cell death. Different letters indicate statistically significant differences determined by one-way ANOVA, followed by Tukey’s HSD test (n = 18 from three independent experiments used as biological replicates, p=0.05). Datapoints with the same shape are from one independent experiment. **(b)** Quantification via LC-MS/MS of 2’cADPR, ADPR, NAM and NAD^+^ in 4-week-old *Nb epss* leaves transiently expressing the indicated constructs. Samples were harvested 2 days post-infiltration. Different letters indicate statistically significant differences determined by one-way ANOVA, followed by Tukey’s HSD test (n=3 biological replicates, p=0.05). Datapoints with the same shape are from one independent experiment. **(c)** and **(d)** *In vitro* quantification of NAD^+^ cleavage by nuclear magnetic resonance (NMR) spectroscopy. **(c)** TN3^TIR^ was incubated for 24 h with 2 mM NAD^+^, 2 mM ATP and Ni-NTA beads in the presence or absence of Factor Xa protease, to remove the MBP tag (which could potentially hinder TIR self-association and influence catalytic activity) while retaining the C-terminal His tag. Factor Xa alone was used as control. Reaction completion was determined from the conversion of NAD^+^ to nicotinamide as described in Methods. In a separate experiment, the concentration of TN3^TIR^ was increased and reactions were incubated for 40 h. Graph was plotted using GraphPad Prism (v11.01). **(d)** Quantification of NAD^+^ cleavage by MBP-TN3^TIR^-His and Factor Xa-cleaved TN3^TIR^-His in the presence of *Arabidopsis* EDS1:PAD4 (*At*EP). Due to limited protein availability, experiments in (c) and (d) were performed as duplicates, while the 40 h reactions were single measurements. **(e)** TN3 tetramer model bound with two molecules of NAD^+^ from AlphaFold Server (https://alphafoldserver.com). UCSF Chimera software (https://www.rbvi.ucsf.edu/chimera) was used to superimpose the obtained structure onto the active form of RPP1 (PDB:7CRC). *Upper panel:* Four different TN3^TIR^ (aa 1-200) chains are shown in different colours, while RPP1^TIR^ (aa 93-254) chains are shown in grey. NAD^+^ is shown in magenta, with predicted local distance difference test (pLDDT) scores of: NAD^+^_(1)_ =72.51 and NAD^+^_(2)_ =69.23. The superposition between TN3 and RPP1 was done using UCF Chimera function MatchMaker between RPP1 Chain A and TN3^TIR^ Chain B. Superposition yielded a root-mean-square deviation (RMSD)=0.81 Å over 153 atom pairs retained after iterative pruning. *Zoomed left panel:* zoom into one of the predicted symmetric AE-interfaces of TN3. αA-domain (in purple) and αE-domain (in yellow) are highlighted. Selected interatomic distances (Å) between key residues of αA and αE were calculated using UCF Chimera. *Zoomed right panel*: Zoom-in of NAD^+^_(2)_ with into the predicted asymmetric BE-interface. E99 residue (in red) with selected interatomic distances with NAD^+^ were calculated using UCF Chimera. BB-loop is indicated in pink. ipTM: interface predicted template modelling.

We quantified TN3 generated nucleotides by liquid chromatography-tandem mass spectrometry (LC-MS/MS) analysis following TN3 transient expression in *Nb eds1 pad4 sag101a sag101b* (*Nb epss*) leaves^34^. As a positive control, we expressed *Arabidopsis* RBA1^11^, which has strong NADase activity and generates 2’cADPR as a product marker and precursor of EPA-stimulating pRib-AMP in *Nb*^35,36^. TN3^WT^ produced 2′cADPR^17^, although to a lower level than RBA1 (**Fig. 2b**). Nevertheless, 2’cADPR amounts were significantly higher than in TN3^E99A^ samples, indicating dependency on TN3^E99^ for 2’cADPR generation (**Fig. 2b**). The NAD^+^ derived cADPR isomer 3′cADPR was not detected in RBA1 or TN3-treated samples (**Supplementary Table 1**). Also, we did not observe differential depletion of NAD^+^ or accumulation of NAD^+^ cleavage products nicotinamide (Nam) and ADPR between TN3^WT^ and TN3^E99A^ extracts (**Fig. 2b**). Expressed TN3 and TN3^E99A^ variants lacking the NB domain (ΔNBS) had similar metabolite profiles as their full-length counterparts (**Fig. 2b**), suggesting that the TN3 NB domain does not alter TIR activity. Metabolite differences were not due to differential protein accumulation (**Extended Data Fig. 3e**). We concluded that TN3 expressed in *Nb* has weak NADase activity but a strong cell death inducing capacity.

We characterized TN3 TIR domain TN3^TIR^ activity *in vitro* using a previously established NADase assay^17,37^. Purified TN3^TIR^ also displayed weak NADase activity with only ∼ 20% of NAD^+^ consumed after 24 h and 40% after 40 h, despite the high protein concentration used (**Fig. 2c**). For comparison, plant TIR domains typically achieve 50-100% NAD^+^ cleavage within 24 h at concentrations of 20-50 µM under similar assay conditions^17,26,28^. Analysis of reaction products by nuclear magnetic resonance (NMR) identified 2’cADPR (**Extended Data Fig. 3f**), as observed in *Nb* (**Fig. 2b**). Neither ADPr-ATP nor di-ADPR were detected using increased concentrations of TN3^TIR^ or at 40 h of reaction (**Extended Data Fig. 3f and g**). A synthetic consensus “Death” TIR domain^17^ served as positive control and under the same conditions produced readily detectable 2’cADPR and ADPr-ATP (**Extended Data Fig. 3f and g**). As TN3 associated with EDS1-PAD4 in *Arabidopsis* (**Extended Data Fig. 1** and **Fig. 1a**), we investigated whether incubation with EDS1-PAD4 (*At*EP) changes the TN3^TIR^ enzymatic output. However, after co-incubation of TN3^TIR^ with *At*EP we did not detect altered NAD^+^ cleavage, even after TN3^TIR^ tag removal and repurification (**Fig. 2d**).

The above data prompted us to investigate whether the TN3^TIR^ domain assembles into a structure containing symmetric and asymmetric dimers necessary for catalysis^4,5,29^. We modelled four TN3^TIR^ protomers containing two NAD^+^ molecules and compared this predicted TN3^TIR^ arrangement with the cryo-EM structure of the active RPP1^TIR^ tetramer^4^ (**Fig. 2e**). Superposition of an individual TN3^TIR^ protomer onto the corresponding TIR domain of activated RPP1^4^ showed a close structural similarity between the individual TIR domains, with symmetric AE-like and asymmetric BE-like interfaces in the TN3^TIR^ tetramer (**Fig. 2e**). Thus, TN3^TIR^ conforms to a catalytically active TIR assembly, despite its comparatively weak NADase activity.

### TN3 is dispensable for EDS1-PAD4 dependent ETI in *Arabidopsis*

As TN3 associated with the EDS1-PAD4 dimer in *Arabidopsis* ETI and PTI activated tissues (**Fig. 1, Extended Data Fig. 1**), we investigated whether mutation of TN3 impacts *Arabidopsis* immune responses mediated by the EPA module^21,38^. For this, we generated three independent CRISPR–Cas9 knockout lines (*tn3-1*, *tn3-2* and *tn3-3*) in *Arabidopsis* accession Col-0, all of which carry an early truncation within the TIR domain (**Extended Data Fig. 4**). The *tn3* lines displayed wildtype RRS1-RPS4 ETI resistance and cell death (**Fig. 3a, Extended Data Fig. 5a and b**). ETI responses to *Hpa* isolate Emwa1 mediated by TNL RPP4^39^, or CNL RPS2 to *Pst* AvrRpt2^40^, were similarly unaffected in the *tn3* mutants (**Fig. 3b**, **Extended Data Fig. 5c**). Therefore, TN3 is not essential for ETI.

**Figure 3.**
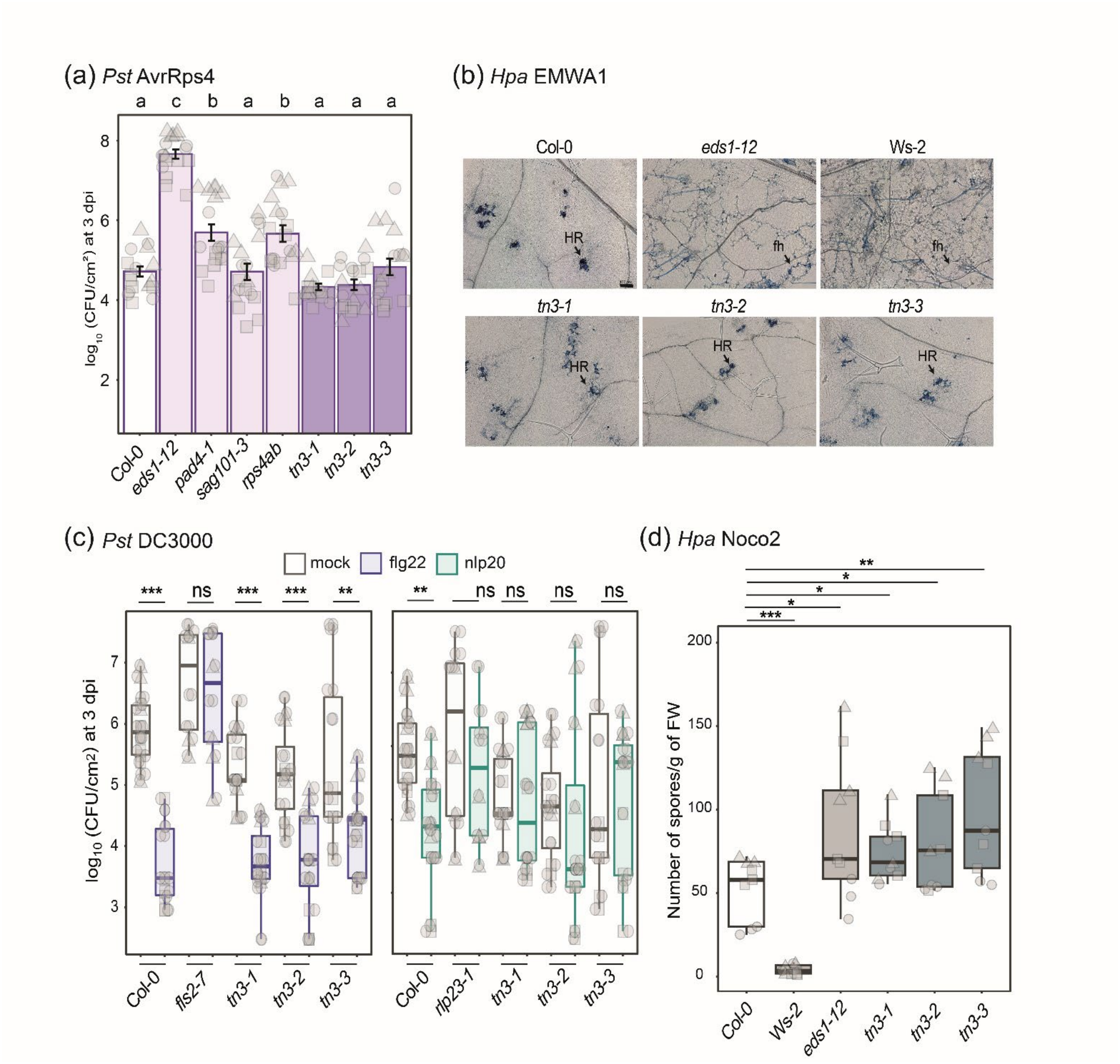
TN3 is not genetically required for EDS1-PAD4-dependent ETI establishment but it is a positive regulator of nlp20-triggered resistance against *Pst* DC3000 and basal immunity against *Hpa* Noco2. **(a)** Growth of *Pst* AvrRps4 in leaves of the indicated genotypes. Leaves of 4.5-week-old plants were syringe-inoculated with bacterial suspensions (OD_600_=0.0005), and bacterial titres were determined as log_10_ colony-forming units (CFUs) per cm^2^ at 3 dpi (n=6 biological replicates from three independent experiments with two leaf discs each). Different letters indicate statistically significant differences determined by one-way ANOVA followed by Tukey’s HSD test (p=0.05). Data-points with the same shape are from one experiment. **(b)** *Hpa* isolate *Emwa1* infection phenotypes of 3-weeks-old plant genotypes, as indicated in the pictures. *Hpa* infected leaves were stained with trypan blue at 6 dpi. Pictures are representative of 3 independent experiments (n=4 per genotype per experiment). HR: hypersensitive response. fh: hyphae. Scale bar=100 µm. (c) Elicitor-induced resistance against infection was performed in 4.5-week-old plants of the indicated genotypes. Leaves were syringe-infiltrated with either mock (DMSO), flg22 or nlp20 (0.5 µM) and challenged with *Pst* DC3000 after 24 h (OD_600_=0.0005). Box plots show bacterial colonization in log_10_ colony-forming units (CFUs) per cm^2^ at 3 dpi (at least n=12 biological replicates from four independent experiments comprising two leaf discs each). Asterisks indicate statistically significant differences according to Student t-test. ***: P≤ 0.0005; **:P≤0.005; ns: non-significant. Data-points with the same shape are from one experiment. (d) *Hpa* isolate Noco2 infection phenotypes of 3-weeks-old plant in the indicated genotypes. Pathogen spores on leaves were counted at 7 days after spray-inoculation with 4 × 10^4^ spores ml^−1^ and normalized to each genotype fresh weight (n=12 biological replicates from three independent experiments comprising 20 plants each). Asterisks indicate statistically significant differences according to Student t-test. ***: P≤ 0.0005; **:P≤0.005; *:P≤0.05; ns: non-significant. Data-points with the same shape are from one experiment.

### TN3 promotes nlp20 induced resistance to bacterial infection and basal immunity to *Hpa*

Given the stronger dependence of RLP23- than FLS2-mediated PTI on the EPA node^21^, we tested whether the *Arabidopsis tn3* mutants affect PTI responses elicited by nlp20 and flg22, respectively recognized by these two PRRs^41,42^. Early PTI outputs, such as reactive oxygen species (ROS) production, mitogen associated protein kinase 3 and 6 (MAPK3/6) phosphorylation, defence gene induction and ethylene accumulation^43^, were similar between *tn3* mutant and wildtype plants (**Extended Data Fig. 6a-d**). Elicitor induced PTI enhances resistance to subsequent pathogen infection as a “late phase” response^41,42^. To test whether TN3 contributes to PTI enhanced resistance, leaves of Col-0 and the *tn3* mutants were infiltrated with mock, flg22 or nlp20, followed 24 h later by infiltration with *Pst* DC3000. Bacterial titres were quantified at 3 d post-infiltration (dpi). As expected, flg22 and nlp20 pretreatments reduced bacterial growth in Col-0, but not in their respective *fls2-7* or *rlp23-1* receptor mutants (**Fig. 3c**). In *tn3* lines, flg22 elicited resistance to *Pst* DC3000 infection remained intact, whereas nlp20 elicited resistance was disabled (**Fig. 3c**), consistent with the preferential engagement of the EPA node in RLP23-mediated PTI^21^. Differences between lines were not attributable to variation in bacterial entry at 0 dpi (**Extended Data Fig. 6e**) or susceptibility after mock pretreatment (**Fig. 3c**). Thus, TN3 has a major role in nlp20 but not flg22 promoted restriction of bacterial infection.

We tested whether TN3 contributes to *Arabidopsis* basal immunity to *Hpa*^40^ by spray-inoculating plants with virulent *Hpa* isolate Noco2 and counting conidiospores on leaves at 7 dpi. As anticipated, accession Col-0 was susceptible and *eds1-12* displayed hyper-susceptibility (indicating fully disabled basal immunity^8^), while accession Ws-2 was resistant (via TNL RPP1 recognition of Noco2^44^). The *tn3* lines displayed similar enhanced susceptibility as *eds1-12* (**Fig. 3d**). Therefore, TN3 is necessary for nlp20 induced resistance to *Pst* bacteria and basal immunity to *Hpa*.

### TN3 NADase activity promotes local to distal resistance signalling

*Arabidopsis* TNL SADR1 mediates local immune amplification around bacterial infection sites in a partially *EDS1* independent manner^7^. Analysis of *Arabidopsis* transcriptomic data (Genevestigator^45^) showed that *TN3* expression clusters strongly with *PAD4*, but not *SADR1*, across diverse stress conditions (**Extended Data Fig. 7a and b**). Also, *Arabidopsis* single-cell RNA-seq data showed strong expression of *TN3* in vascular system-associated procambium cells distal to fungal infection sites, whereas *SADR1* expression remained low in these tissues^23^. Furthermore, *TN3* and *PAD4*, but not *SADR1*, were upregulated in systemic acquired resistance (SAR) induced by *P. syringae* pv *maculicola (Psm)* infection, similar to the SAR marker gene *FLAVIN-DEPENDENT MONOOXYGENASE 1* (*FMO1)*^46,47^ (**Extended Data Fig. 7c**). Therefore, we tested whether TN3 functions with EDS1-PAD4 in spatial immune propagation by adjusting a previous assay monitoring immune signal relay from local to adjacent (systemic neighbour or distal) tissues^48^. Local immune activation was achieved by infiltrating one half of an *Arabidopsis* leaf with mock, nlp20 or *Pst* AvrRps4, while the non-infiltrated half was used to assess distal responses over time (**Fig. 4a**). *TN3* was rapidly induced in local and distal tissues following nlp20 treatment and somewhat later following *Pst* AvrRps4 infection (**Fig. 4a; Extended Data Fig. 7d**). *SADR1* induction remained largely restricted to local tissues, consistent with its role in local pathogen resistance^7^ (**Extended Data Fig. 7e**). In *pad4-1* and *adr1 adr1-L1 adr1-L2/nrg1.1 nrg1.2 (a3n2; helperless)* mutants^38^, induced *TN3* expression was abolished in local and distal tissues following both treatments and distal *TN3* expression was strongly reduced in the *a3n2* mutant (**Extended Data Fig. 7f and g**), indicating that *TN3* induction is dependent on EDS1-PAD4 and helper NLRs.

**Figure 4.**
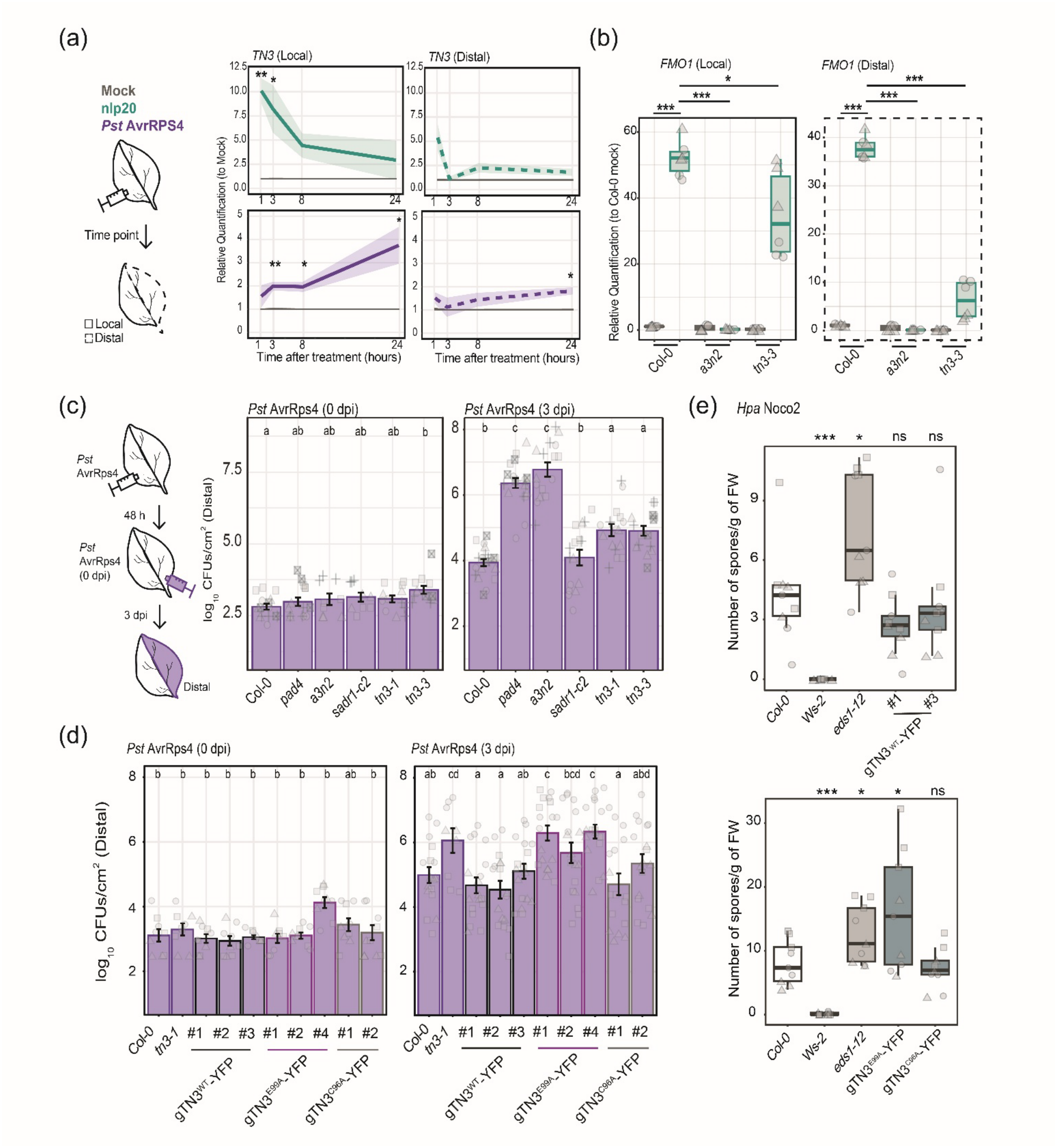
*TN3* positively contributes to immune signalling propagation from local infected to distal tissues. **(a)** *Left panel*: Experimental design. *Right panels*: Induction of *TN3* in 5-week-old Col-0 plants treated as indicated in the left panel. *TN3* transcript levels were determined by RT-qPCR at the indicated time-points (x-axis). Relative expression was normalized to *UBQ5* and mock-treated samples were set to 1. Shades in the line-plot indicate mean expression ± S.D. (n=9 biological replicates from three independent experiments). Asterisks indicate statistically significant differences according to Student t-test. **: P≤ 0.005; *:P≤0.05. **(b)** Induction of *FMO1* in 5-week-old plants of the indicated genotypes. Transcript levels were determined by RT-qPCR at 24 h after mock (DMSO) and nlp20 (0.5 µM) treatments as indicated in left panel (a). Relative expression was normalized to *UBQ5* and Col-0 mock samples were set to 1. Bars indicate mean expression ± s.e.m. (n=6 from two independent experiment). Asterisks indicate statistically significant differences according to Student t-test. ***: P≤ 0.0005; *:P≤0.05. **(c)** *Left panel:* Experimental design. *Right panels*: Growth of *Pst* DC3000 AvrRps4 in distal tissues of the indicated genotypes. Leaves of 5-week-old plants were syringe-inoculated with bacterial suspensions (OD_600_: 0.01 locally, OD_600_: 0.001 distally) as indicated in the left panel, and bacterial titres were determined as log_10_ colony-forming units (CFUs) per cm^2^ at 0 (left) and 3 (right) dpi (n=16 biological replicates in four independent experiments comprising two leaf discs each). Different letters indicate statistically significant differences determined by one-way ANOVA followed by Tukey’s HSD test (p=0.05). Data-points with the same shape are from one experiment. **(d)** Growth of *Pst* AvrRps4 in distal tissues of the indicated genotypes (experiment layout shown in left panel c). Leaves of 5-week-old plants were syringe-inoculated with bacterial suspensions (OD_600_: 0.01 locally, OD_600_: 0.001 distally), and bacterial titres were determined as log_10_ colony-forming units (CFUs) per cm^2^ at 0 (left) and 3 (right) dpi (n=12 biological replicates in three independent experiments comprising two leaf discs each). Different letters indicate statistically significant differences determined by one-way ANOVA followed by Tukey’s HSD test (p=0.05). Data-points with the same shape are from one experiment. **(e)** *Hpa* isolate Noco2 infection phenotypes of 3-weeks-old plant in the indicated genotypes. For complementation transgenic plants, the following lines were used: gTN3^WT^-YFP lines #1 and #3; gTN3^E99A^-YFP line #1; gTN3^C96A^-YFP line #1. Pathogen spores on leaves were counted at 7 days after spray-inoculation with 4 × 10^4^ spores ml^−1^ and normalized to each genotype fresh weight (n=9 biological replicates in three independent experiments comprising twenty plants). Asterisks indicate statistically significant differences according to Student t-test. ***: P≤ 0.0005; *:P≤0.05; ns: non-significant. Data-points with the same shape are from one experiment.

We measured expression of EDS1-PAD4 dependent defence marker genes in local and distal tissues following nlp20 treatment. While local induction of *CALMODULIN-BINDING PROTEIN 60-LIKE G* (*CBP60g*) and *PATHOGENESIS-RELATED PROTEIN 1* (*PR1*)^40^ was similar between *tn3-3* and Col-0, their distal induction was impaired in *tn3-3* (**Extended Data Fig. 8a**). Also, induction of the SAR marker *FMO1* was reduced in *tn3-3* local and distal tissues, compared to Col-0 (**Fig. 4b**). Following local pre-infection with *Pst* AvrRps4, *tn3-1 and tn3-3* distal tissues exhibited increased susceptibility to *Pst* AvrRps4 compared to Col-0, whereas the *sadr1-c2* mutant resembled the wildtype plants^7^ (**Fig. 4c**). Similar results were obtained using virulent *Pst* DC3000 as a local resistance stimulus against distal infection (**Extended Data Fig. 8b**). The *tn3* distal defects were less severe than those of *pad4-1* and *a3n2* mutants. We therefore concluded that TN3 probably contributes with additional EPA branch components to distal defence propagation.

To test whether TN3 NADase activity is required for *Arabidopsis* local to distal immune signalling, we generated complementation lines expressing genomic TN3^WT^-YFP, TN3^E99A^-YFP or TN3^C96A^-YFP in the *tn3-1* background (**Extended Data Fig. 9a**). In *Pst* AvrRps4 distal resistance assays, TN3^WT^-YFP and TN3^C96A^-YFP restored *tn3-1* resistance (**Fig. 4d**). By contrast, TN3^E99A^-YFP lines remained susceptible. Similarly, TN3^WT^-YFP and TN3^C96A^-YFP, but not TN3^E99A^-YFP, restored basal resistance to *Hpa* Noco2 (**Fig. 4e**). TN3^WT^-YFP and TN3^E99A^-YFP displayed a nuclear-cytoplasmic localization under all conditions tested (**Extended Data Fig. 9b**). Therefore, TN3 NADase activity is essential for its role in promoting distal immunity to bacteria and basal resistance to *Hpa*.

### TN3 confers immune responsiveness to systemic signals

We investigated whether TN3 is required for the production and/or perception of mobile immune signals, using an established petiole exudate (PeX) assay^48^. PeXs collected from *Pst* AvrRps4 treated Col-0 or *tn3-1* leaves were infiltrated locally into untreated plants, followed by a distal infection assay (**Extended Data Fig. 10a**). PeXs derived from *Pst* AvrRps4 treated *tn3-1* plants induced resistance in Col-0 leaves (**Fig. 5a**), indicating that TN3 is not essential for mobile immune signal generation. By contrast, neither Col-0 nor *tn3-1* derived PeXs stimulated resistance when applied to the *tn3-1* mutant, although both PeXs were effective in Col-0 (**Fig. 5a**). Differences between Col-0 and *tn3*-1 were not explained by variation in distal bacterial loads (at 0 dpi) or bacterial contamination of PeX samples (**Extended Data Fig. 10b and c**). These results show that TN3 is dispensable for systemic immune signal generation but has a measurable role in systemic immune signal sensing or transduction in responding tissues.

**Figure 5.**
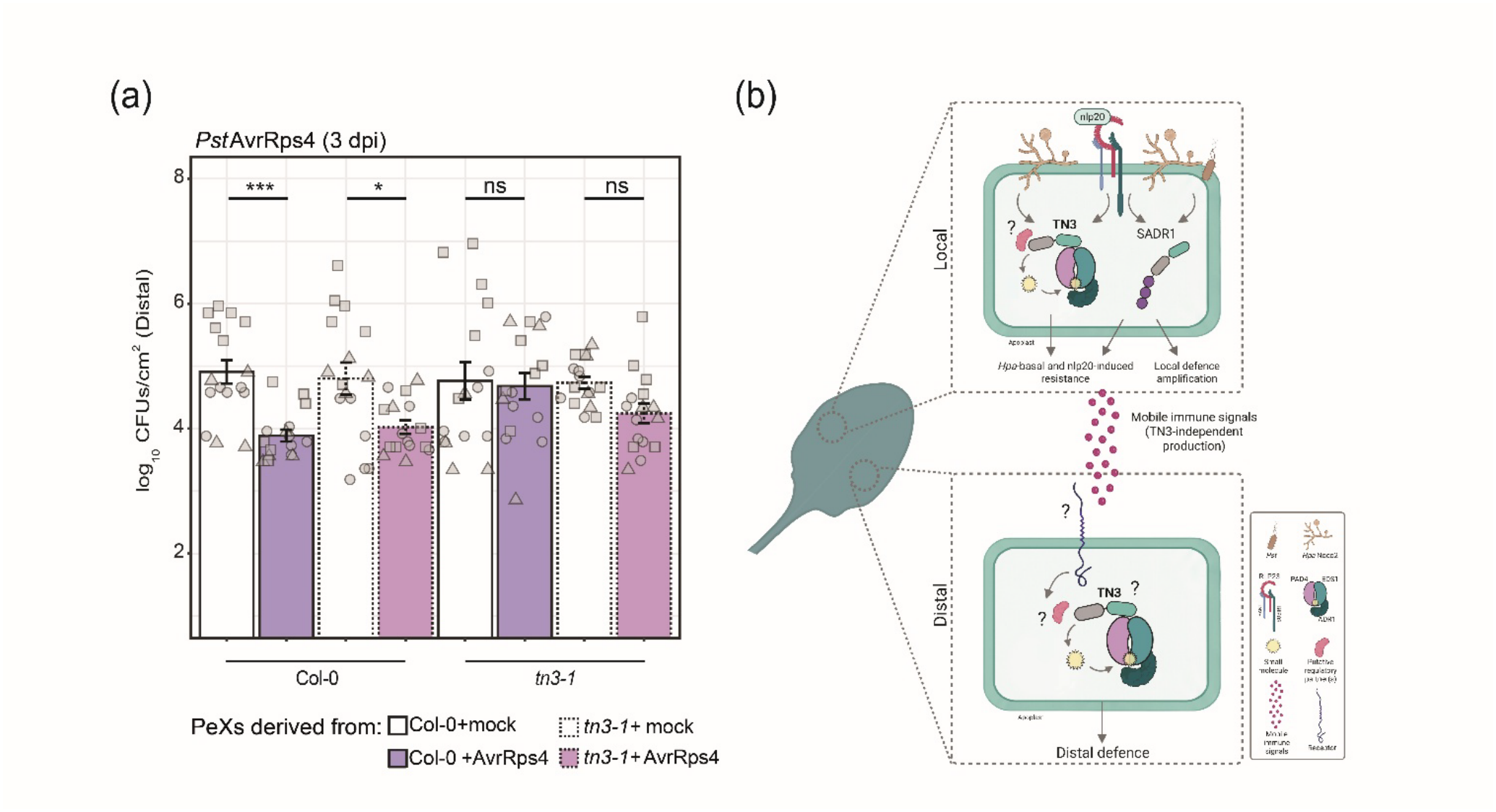
TN3 is required for sensing systemically travelling molecules. **(a)** Growth of *Pst* AvrRps4 in distal tissues in 5-week-old Col-0 and *tn3-1* plants pre-treated with petiole exudates (PeXs) collected from Col-0 and *tn3-1,* after mock or *Pst* AvrRps4 (OD_600_: 0.0005) treatment. Bacterial titres were determined as log_10_ colony-forming units (CFUs) per cm^2^ at 3 dpi (n=16 biological replicates in three independent experiments comprising two leaf discs each). Asterisks indicate statistically significant differences according to Student t-test. ***: P≤ 0.0005; *:P≤ 0.05; ns: non-significant. Data-points with the same shape are from one experiment. **(b)** Proposed model for TN3 function in spatial immune propagation. Following local immune activation, functionally specialised TIR proteins contribute to distinct defence outputs. TN3 operates within the EDS1-PAD4-ADR1 signalling network to promote *Hpa* basal and nlp20 induced resistance, whereas SADR1 contributes to local defence amplification. Mobile immune signals generated independently of TN3 activate defence responses in distal tissues where TN3 is required for the establishment of resistance. TN3 function requires its conserved TIR catalytic residue, suggesting that TN3-mediated immune signalling relies on the production of small molecules whose molecular identities was not characterized. TN3 may cooperate with additional regulatory partners which influence its enzymatic activity and/or signalling capacity, potentially facilitating the generation and transfer of TIR-derived small molecules to EDS1-PAD4. The molecular identity of mobile signals and mechanisms linking their perception to TN3 activity remain unresolved. Question marks indicate hypothetical molecular components and signalling events. This model supports a defence relay mechanism in which distinct TIR enzymes are preferentially recruited at different stages of the immune response to coordinate defence across cells and tissues. Figure was generated with Biorender.com.

## Discussion

TIR enzymes have emerged as key regulators of bacterial and plant immunity^49^. In mammals, most TIR-domain proteins are recruited as non-enzymatic immune signalling adaptors. A seeming outlier is human TIR-domain protein SARM1 which, upon activation, triggers axon degeneration through TIR enzymatic depletion of NAD^+^^50^. Wide sampling of bacterial genomes has revealed multiple TIR NADase-based immune signalling mechanisms in defence against bacteriophage infection (for example the Thoeris systems)^49^. In these systems, various TIR NADase-generated cyclic or otherwise modified ribosylated nucleotide products promote bacterial cell suicide. Angiosperm plants also rely on TIR catalysed ribosylated nucleotide SMs to mobilize anti-pathogen defence^16,51^. How different plant TIR enzymes and their immune-stimulating SM products contribute, and potentially cooperate, across cells and tissues is not known.

Here, we provide genetic, structural and molecular evidence that *Arabidopsis* TN3 is a pathogen-induced NADase with a specialized role in spatial immune propagation. Our collective data support a TN3 function, as part of the EPA node, that promotes an immune state in local and distal (neighbour) leaf cells (**Fig. 4, Extended Data Fig.7 and Extended Data Fig. 8**). Hence, TN3 is not required for ETI and early PTI outputs but is important for establishing basal immunity that limits the spread of the filamentous pathogen *Hpa* and for PTI induced ‘late phase’ resistance to virulent bacteria (**Fig. 3 d-c**). We further delineate a TN3 NADase contribution to distal perception and/or cell responsiveness to mobile signals in systemic immune propagation (**Fig. 4d and 5a**). These new insights into TIR-based signalling in *Arabidopsis* support a defence relay mechanism in which particular TIR-domain enzymes are preferentially engaged at different stages of the plant immune response (**Fig. 5b**). A compelling example of such differentiation is the distinct contributions of SADR1 locally at the border of pathogen infection foci^7^ (and this study) and TN3 operating in local to distal immune propagation (**Fig. 5b**). It is conceivable that the large repertoire of Brassicales TIR-domain genes (∼160 in *Arabidopsis*) compared to other lineages, has enabled diversified TIR immune functions.

*Arabidopsis* TN3 expression was induced locally and distally via the EPA node in RLP23 PTI and RRS1-RPS4 ETI responses (**Fig. 4a, Extended Data Fig. 7**). TN3 was also found to associate with EDS1-PAD4 in locally responding tissues (**Fig.1a**), indicating TN3 proximity to EDS1-PAD4. The co-localization might create a favourable subcellular micro-environment for signalling and, because EDS1-PAD4 activating SMs (pRib-AMP and pRib-ADP) are intrinsically unstable^18,19,35^, enhance their transfer to the SM receptor machinery and consequent ADR1 recruitment. In our *in vitro* analysis, TN3 NADase capacity was not obviously altered by the presence of EDS1-PAD4 (**Fig. 2d**), suggesting that the EDS1-PAD4 small molecule transducers do not directly affect TN3 activity. Nevertheless, the limited NAD⁺ hydrolysis by TN3 *in vivo* and *in vitro* (**Fig. 2b-d**) raises the possibility that TN3 utilises alternative substrates or catalyses distinct reactions, as found in bacterial TIR enzymes^52^. In future studies, it will be useful to determine whether other factors influence TN3 enzyme efficiency and/or substrate preference.

A recent report suggested there is scope for TIR enzyme fine-tuning^17^. As TN3 displayed weak NADase activity in *in vitro* and *in planta* assays and an AF3-modelled TN3 TIR tetramer conforms to the canonical TIR-TIR NADase arrangement (**Fig. 2**), we speculate that further, potentially *Arabidopsis*-specific, inputs could affect TN3 protein function (**Fig. 5b**). While TN3 has a restricted phylogenetic distribution (**Extended Data Fig. 2**), we cannot rule out a broadly conserved spatial immune signalling function across flowering plants through functionally analogue proteins.

This study of *Arabidopsis* TN3 shows that TIR enzymes can be preferentially recruited for defence signal propagation beyond initial pathogen detection in PTI and ETI, thus highlighting the versatility of TIR enzyme response modules in plant defence regulation (**Fig. 5b**).

## Material and Methods

### Plant material and growth conditions

*Arabidopsis thaliana* and *Nicotiana benthamiana* mutants used in this study are listed in **Supplementary Table 2**. *Arabidopsis* plants were grown for 3 to 5 weeks under a 10-h-light (80–150 µMol/m^2^⋅s)/14-h-dark regimen at 22°C/20°C and ∼65% relative humidity, and kept under the same conditions after treatments. Before assays, *N. benthamiana* plants were grown for 4 to 6 weeks under a greenhouse 16-h-light/8-h-dark regimen at ∼24°C.

### *Arabidopsis* IP and sample preparation for LC–MS/MS

*Arabidopsis* plants (4-5-week-old) were syringe-infiltrated with mock (DMSO) or 0.5 μM nlp20 and harvested after 3 h. This experiment was performed together with our previously reported study^21^. Protein extraction and IP using anti-GFP agarose beads (Chromotek) were performed as described previously ^24^.

Proteins (from GFP-trap enrichment) were submitted to an on-bead digestion. In brief, dry beads were re-dissolved in 25 μl digestion buffer 1 (50 mM Tris, pH 7.5, 2M urea, 1 mM DTT and 5 ng μl−1 trypsin) and incubated for 30 min at 30 °C in a Thermomixer with 400 r.p.m. Next, beads were pelleted and the supernatant was transferred to a fresh tube. Digestion buffer 2 (50 mM Tris, pH 7.5, 2 M urea and 5 mM CAA) was added to the beads. After mixing, the beads were pelleted and supernatants were collected. Combined supernatants were incubated overnight at 32 °C in a Thermomixer with 400 r.p.m.; samples were protected from light during incubation. The digestion was stopped by adding 1 μl TFA and desalted with C18 Empore disc membranes according to the StageTip protocol. Dried peptides were re-dissolved in 2% ACN and 0.1% TFA (10 μl) and diluted to 0.2 μg μl^−1^ for analysis. Samples were analysed using an EASY-nLC 1000 (Thermo Fisher) coupled to a Q Exactive mass spectrometer (Thermo Fisher). Peptides were separated on 16-cm frit-less silica emitters (New Objective; with an inner diameter of 75 μm), packed in-house with reversed-phase ReproSil-Pur C18 AQ 1.9 μm resin (Dr. Maisch). Peptides were loaded on the column and eluted for 115 min using a stepwise linear gradient of 5% to 95% solvent B (0–5 min, 0-5% B; 5–65 min, 5-20% B; 65–90 min, 20-35% B; 90–100 min, 35-55% B; 100–105 min, 55-95% B; 105–115 min, 95% B) (solvent A 0% ACN and 0.1% FA; solvent B 80% ACN and 0.1% FA) at a flow rate of 300 nl min^−1^. Mass spectra were acquired in data-dependent acquisition mode with a TOP15 method. MS spectra were acquired in the Orbitrap analyser with a mass range of 300–1,750 m/z at a resolution of 70,000 FWHM and a target value of 3 × 10^6^ ions. Precursors were selected with an isolation window of 2.0 m/z. HCD fragmentation was performed at a normalized collision energy of 25. MS/MS spectra were acquired with a target value of 10^5^ ions at a resolution of 17,500 FWHM, a maximum injection time of 55 ms and a fixed first mass of m/z 100. Peptides with a charge of +1, greater than 6 or with unassigned charge state were excluded from fragmentation for MS2; dynamic exclusion for 30 s prevented repeated selection of precursors. Raw data were processed using MaxQuant software (version 1.6.3.4; http://www.maxquant.org/) with label-free quantification (LFQ) and iBAQ enabled. MS/MS spectra were searched by the Andromeda search engine against a combined database containing the sequences from *A. thaliana* (TAIR10_pep_20101214, https://www.arabidopsis.org/download/index-auto.jsp?dir=%2Fdownload_files%2FProteins%2FTAIR10_protein_lists) and sequences of 248 common contaminant proteins and decoy sequences. Trypsin specificity was required and a maximum of two missed cleavages were allowed. The minimal peptide length was set to seven amino acids. Carbamidomethylation of cysteine residues was set as fixed, and oxidation of methionine and protein N-terminal acetylation were set as variable modifications. Peptide spectrum matches and proteins were retained if they were below a false discovery rate (FDR) of 1%. Statistical analysis of the MaxLFQ values was carried out using Perseus (version 1.5.8.5; http://www.maxquant.org/). Quantified proteins were filtered for reverse hits and hits ‘identified by site’, and MaxLFQ values were log2 transformed. After grouping samples by condition, only those proteins that had three valid values in one of the conditions were retained for the subsequent analysis. Two-sample t-tests were performed using a permutation-based FDR of 5%. Alternatively, quantified proteins were grouped by condition and only those hits that had four valid values in one of the conditions were retained. Missing values were imputed from a normal distribution (1.8 downshift, separately for each column). Volcano plots were generated with Perseus using a FDR of 0.05 and an S0 = 1. The Perseus output was exported and further processed using Excel (**Supplementary Information 1**).

### AlphaFold 3 structure prediction and protein model analyses

Structural models of TN3 were generated using the AlphaFold Server running AlphaFold 3 (AF3) Predictions were performed using the Arabidopsis TN3 full-length sequence or the indicated TN3 TIR-containing region (residues 1–220). Depending on the analysis, TN3 was modelled as a monomer, dimer or tetramer, either in the absence or presence of ADP or NAD^+^. Ligands were specified using the corresponding chemical component available through the AlphaFold Server. For oligomeric predictions, identical TN3 sequences were supplied at the indicated stoichiometry. Five structural predictions were generated by AF3 for each modelling condition. Model 0, which showed high prediction confidence and no predicted steric clashes, was used for structural visualization and subsequent analyses. Prediction confidence was assessed using the AlphaFold-provided predicted template modelling (pTM), interface predicted template modelling (ipTM), predicted local distance difference test (pLDDT) and predicted aligned error (PAE) metrics. For ligand-containing models, ligand confidence was additionally evaluated from the mean per-atom pLDDT values of the corresponding ligand chain. Protein–protein interfaces were further assessed using chain-pair ipTM and PAE values, where indicated.

Structural models were inspected and analysed using UCSF Chimera (version 1.19). Protein structures were superimposed using the MatchMaker tool. For comparison of TN3 with the activated RPP1 TIR oligomer, the TN3 TIR domain was aligned to the corresponding RPP1 TIR domain from the experimentally determined RPP1–ATR1 resistosome structure (PDB 7CRC^4^). Structural similarity was evaluated from Cα root-mean-square deviation (RMSD) values, following MatchMaker superposition. Protein–protein and protein–ligand contacts were analysed in UCSF Chimera using the Find Clashes/Contacts tool. Contacts were identified using an overlap cut-off of −0.4 Å, with the hydrogen-bond overlap reduction set to 0 Å; contacts between atoms separated by four or fewer covalent bonds were excluded. Interatomic distances were measured directly between the indicated atoms in the predicted structures. Residues contributing to predicted interfaces or ligand-binding pockets were identified from these contact analyses. For the TN3 tetramer-NAD^+^ model, NAD^+^ contacts with individual TN3 protomers were analysed independently to determine contributions from neighbouring TIR domains to the predicted ligand-binding site.

### Protein sequence alignment and phylogenetic analyses

For TN3 protein alignment, protein sequences for TN3 (AT1G66090), RPP1 (AT3G44480), RPS4 (AT5G45250), TN2 (AT1G17615), TN13 (AT3G04210), RBA1 (AT1G47310) and TX14 (AT2G32140) were taken from TAIR (https://www.arabidopsis.org/). The sequences were then aligned with SnapGene software (v. 8.0.2) using Multiple Alignment using Fast Fourier Transform (MAFFT) default settings.

Phylogenetic analysis of TN3 was performed based on the NB-ARC domain. We selected the following 16 genomes from Phytozome (v12) and Solgenomics (v1.0.1): *A. halleri, A. lyrata, A. thaliana, C. grandiflora, C. rubella, B. rapa FPsc, B. oleracea, E. salsugineum, C. papaya, G. raimondii, T. cacao, L. usatissimum, P. trichocarpa, P. vulgaris, S. lycopersicum* and *N. benthamiana.* Monocot orders were excluded from the analyses, because it was reported that they only have TNPs and TIR-only proteins^12^. After searching for the TN3-like proteins in the aforementioned genomes (BLASTP, E<0.01), we extracted the NB-ARC domain with HMMER^53^ (E<0.01) and used them for the MAFFT^54^ alignment with two alternative alignment strategies (Global alignment with Iterative refinement, G-INS-i and Fast Fourier Transform-Normalized Similarity, FFT-NS) to assess the robustness of the inferred phylogenetic relationships. Phylogenetic analyses were performed using RAxML^55^. Phylogenetic trees were visualized in R (v 4.3.3) using the packages *ape*^56^ and *ggtree*^57^. The ML tree inferred from the G-INS-i alignment is presented in **Extended Data Fig. 2**.

### Generation of expression vectors

For assays in *Nicotiana benthamiana*, TN3 coding sequences, excluding stop codons, were amplified from *Arabidopsis* Col-0 cDNA using TOPO cloning oligonucleotides (**Supplementary Table 3**). Amplification was performed using Phusion (NEB) polymerase, and sequences were cloned into pENTR/D-TOPO vector and verified by Sanger sequencing. Site-directed mutagenesis was used to introduce mutations using specific oligonucleotides (Supplementary Table S2), as described previously ^8^. Sequences were recombined into the pXCSG-GW-YFP expression vector using LR Clonase II (Life Technologies), with correct insertion confirmed by restriction enzyme digests. For vectors construction in Figure 2b, the coding sequences of TN3, TN3^E99A^ and RBA1^TIR^ (aa 1-191) into pUC19 entry vector and subsequently recombined into pEarly 101 (C-terminal 4×MYC with 35S promoter), using Gateway™ LR Clonase™ II (11791020, Invitrogen™). ΔNBS-TN3^WT^ and ΔNBS-TN3^E99A^ were instead cloned into pCAMBIA (C-terminal Flag with UBQ10 promoter). All these destination vectors were transformed into *Agrobacterium tumefaciens* GV3101.

For TN3 complementation studies in *tn3-1* mutants, approximately 3 kb of the upstream regulatory region of the *Arabidopsis TN3* gene were amplified using high-fidelity Phusion (NEB) polymerase from Arabidopsis Col-0 gDNA, with oligonucleotides indicated in **Supplemental Table 3**. The integrity and size of the PCR products were confirmed by agarose gel electrophoresis, and the purified upstream regions were ligated into pXCSG-GW-YFP vector, replacing the 35S promoter.

### Generation of constructs and proteins purification for *in vitro* enzymatic assay

The TIR domain of TN3 (AT1G66090, residues 25-190) was codon-optimised, synthesised, and cloned into the pMAL-C4x expression vector by GenScript Biotech Australia PTY LTD (FlashGene service). The construct comprises, in the following order: N-terminal maltose-binding protein (MBP) tag, linker, Factor Xa protease cleavage site, TN3 TIR domain, TEV protease recognition sequence and a C-terminal hexa-histidine tag. The plasmid was transformed into *Escherichia coli* BL21 (DE3) cells, and protein expression was induced using autoinduction medium^58^. Recombinant MBP-TN3^TIR^-His protein was purified by immobilised metal affinity chromatography (IMAC) followed by size exclusion chromatography (SEC) as described previously^17^. Purified protein was snap-frozen in liquid nitrogen and stored at -80°C. For preparation of MBP-tag free protein, MBP-TN3^TIR-His^ was incubated with Factor Xa protease (New England Biolabs) at a 100:1 (w/w) substrate-to-protease ratio for 4 h at room temperature. Following cleavage, 100 µL Ni-NTA beads was added to capture TN3^TIR^-His and separate it from the released MBP tag. The beads were washed 5x in wash buffer (50 mM HEPES, 150 mM NaCl, 30 mM imidazole, pH 7.5). Bound protein was eluted in 500 µL of elution buffer (50 mM HEPES, 150 mM NaCl, 300 mM imidazole pH 7.5) and further purified on a Superdex 75 10/300 GL column (Cytiva) pre-equilibrated in gel filtration buffer (GFB, 10 mM HEPES, 150 mM NaCl, pH 7.5). This step resolved cleaved TN3^TIR^-His from residual uncleaved MBP-TN3^TIR^-His.

Previously generated *At*EDS1 and *At*PAD4 expression plasmids^35^ were expressed in *Spodoptera frugiperda* (Sf9) cells by the National Biologics Facility (NBF – The University of Queensland). Protein expression was performed largely as previously described^35^, except that Sf9 cells were cultured in ESF 921TM media for 96 h at 21°C]. Cells were harvested by centrifugation at 12,000 x g for 30 min at 4°C and stored at -80°C until purification. Cell pellets were resuspended in wash buffer and lysed by sonication. The lysate was clarified by centrifugation at 16,000 x g for 45 min at 4°C, and the resulting supernatant was incubated with 200 µL of Ni-NTA resin for 2 h at 4°C. The resin was washed 5x with wash buffer and bound protein was eluted with elution buffer. The eluate was loaded onto a Superdex 200 10/300 GL column (Cytiva) pre-equilibrated in gel filtration buffer (GFB, 10 mM HEPES, 150 mM NaCl, pH 7.5). Fractions containing the *At*EDS1:*At*PAD4 complex were identified by SDS-PAGE, pooled, and concentrated to 45 µM. Purified protein was aliquoted, snap-frozen in liquid nitrogen, and stored at -80°C.

### Transient protein expression and cell death assays in *Nicotiana benthamiana*

*Agrobacterium tumefaciens* strains GV3101 pMP90RK containing the plasmid of interest and strains expressing the viral DNA silencing repressor p19 and the RNA silencing repressor Cucumber Mosaic Virus 2b were incubated in induction buffer (10 mM MES pH 5.6, 10 mM MgCl_2_, 150 µM acetosyringone) for 2 h in the dark at room temperature. Protein samples for immunoblot assays were collected at 2 dpi, and cell death was measured at 3 dpi. Twelve 6 mm leaf discs from infiltrated *N. benthamiana* leaves were washed with ddH2O for 30 min at room temperature and then placed in a 24-well plate with ddH2O. Conductivity was measured immediately and after 24 h of incubation at room temperature using a Horiba Twin Model B-173 conductometer.

For transformation of constructs used for NAD^+^ metabolites detection, Agrobacteria transformed with indicated vectors were cultured in LB medium with appropriate antibiotics at 28 ℃ overnight. The bacteria were resuspended in 10 mM MgCl2, 10 mM MES (pH 5.6) and 150 μM acetosyringone, and co-infiltrated into leaves of 4-week-old *Nb epss* using 0.6 OD_600nm_. After 36 hpi, four leaf discs (8 mm in diameter) collected from 3 different plants were homogenized into powder with liquid nitrogen. The tissue was resuspended in 200 µL 70% (v/v) methanol and incubated for 2 h at 4 ℃. The samples were subsequently centrifuged and stored at -80°C for later LC-MS/MS analyses.

### Liquid chromatography tandem-mass spectrometry (LC-MS/MS) metabolite measurement

NAD^+^-derived compounds were analysed on a QTRAP 6500 mass spectrometer (AB Sciex) coupled to an Agilent 1290 UHPLC using an XSelect HSS T3 column (100 × 3.0 mm, 2.5 µm; Waters). The injection volume was set at 1 μL. The mobile phases were 2 mM ammonium acetate (A) and methanol (B). The column was maintained at 40 °C with a flow rate of 0.4 mL min^-1^, and the gradient for mobile phase B was: 0–3 min, 1 %; 3–9 min, 1–80 %; 9–9.5 min, 95 %; 9.5–11 min, 95 %; 11.1–15 min, 1%. Analytes were detected in the multiple reaction monitoring (MRM) mode. The optimized ESI operating parameters for positive mode were: ion spray voltage, 4 kV; ion spray temperature, 450 °C; curtain gas, 35 psi; ion source gas 1, 55 psi; ion source gas 2, 55 psi. Compound identities were confirmed by comparison of mass and retention time with 2′cADPR, 3′cADPR, ADPR, NAM and NAD^+^ standards (Biolog). Data were acquired with Analyst 1.6.3 software (AB SCIEX) and processed using MultiQuant 3.0.2 software (AB SCIEX).

### *In vitro* enzymatic assay

Cleavage of NAD^+^ and formation of reaction products was monitored by nuclear magnetic resonance (NMR) spectroscopy and matrix-assisted laser desorption/ionisation-Time of flight mass spectrometry (MALDI-TOF MS) as described previously^17,37^. Briefly, protein was incubated at indicated concentrations with 2 mM NAD^+^ and ATP in the presence of Ni-NTA beads (20% of total reaction volume). Reactions were quenched by dilution and acidification, and samples were transferred to 3 mm Bruker SampleJet^TM^ NMR tubes. Spectra were recorded on a Bruker 700 MHz Avance III HD with a TCI cryoprobe. Spectra were acquired using water suppression through excitation sculpting with a water-selective 180° flip-back pulse (zgesfpgp). Spectra were collected using 512 scans and a 1 s interscan delay. All spectra were processed and analysed in TopSpin™ (v4.5, Bruker). To quantify NAD^+^ cleavage, the integrals of a NAD^+^ singlet at 9.422 ppm and nicotinamide (Nam) singlet at 9.234 ppm (chemical shifts referenced to Sodium trimethylsilylpropanesulfonate) were extracted from TopSpin output files. Percentage reaction completion was calculated as:

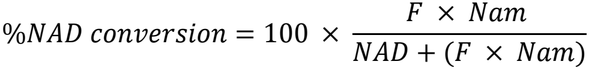

where NAD (NAD^+^) and Nam represent the respective peak integrals and *F* is a response factor (1.592436) correcting for differences in NMR signal response between NAD^+^ and Nam. The response factor was determined experimentally from a calibration curve using standards corresponding to 0, 20, 40, 60, 80 and 100% conversion of NAD^+^ to Nam.

### Generation of *Arabidopsis* CRISPR/Cas9 mutants and Arabidopsis complementation lines

Guide RNA design was performed using CRISPR-P 2.0 (http://crispr.hzau.edu.cn/CRISPR2/) with TN3 CDS sequence from Arabidopsis as input. Guide RNA sequences used are shown in Extended Data Figure 4. Guide RNAs with high on-target scores were designed close to the start codon. The gRNA multiplex vectors were prepared as described previously^59,60^ and transformed into *Agrobacterium* GV3101 (pMP90) for *Arabidopsis* transformation. *Arabidopsis* Col-0 plants were transformed as described previously^61^. Homozygous *tn3* mutants were selected from which the Cas9 construct had been removed from the genome.

For transgenic complementation lines transformation, *tn3-1* mutant was transformed as described previously^61^. Homozygous lines with single insertion were selected via antibiotic resistance. Complementation was validated by gene expression and western blot analysis. For transgenic complementation lines transformation, *tn3-1* mutant was transformed as previously described^61^. Homozygous lines with single insertion were selected via antibiotic resistance. Complementation was validated by gene expression and Western blot analysis.

### Immunoblot analysis in *Nicotiana benthamiana*

To test accumulation of proteins in *N. benthamiana* transient expression assays, four 10-mm leaf discs each were harvested at 2 dpi, ground in liquid nitrogen to powder, and boiled in 150 μL 2× Laemmli buffer for 10 min at 95°C. For Arabidopsis lines, two leaves per sample were processed in the same manner. The proteins were resolved on 8% (v/w) or 10% (v/w) SDS-PAGE (Bio-Rad) and transferred using the wet transfer method onto a nitrocellulose membrane (GE Healthcare Life Sciences). For protein detection, primary antibodies (anti-GFP [Roche]), were used in the dilution 1:5000 (1× TBST, 2% [v/w] milk powder, 0.01% [v/w] NaAz). Secondary HRP-conjugated antibodies (Sigma-Aldrich) were applied in the dilution 1:5000. Detection of the signal was performed with enhanced luminescence assays Clarity and Clarity Max (Bio-Rad) using ChemiDoc (Bio-Rad). For loading control, membranes were stained with Ponceau S (Sigma-Aldrich).

### Bacterial infection assays

*Pseudomonas syringae* pv *tomato* DC3000 pVSP61 empty vector (EV), AvrRps4 and AvrRpt2^34,38,40^ were syringe-infiltrated into leaves at OD_600nm_ 0.0005 in 10 mM MgCl_2_. Bacterial titers were measured at day 0 and 3 days after infiltration, as described previously ^34^.

For cell death assays, *Pseudomonas fluorescens* 0-1 pEDV6 AvrRps4^34^ (an engineered strain having a functional type 3 secretion system, T3SS) was resuspended at a final OD_600nm_ 0.2 in 10 mM MgCl_2_, and vacuum infiltrated for 2 minutes into 12 leaf discs per genotype for each independent experiment. Ion leakage assays were performed at 0 and 8 hours after infiltration as described previously^34^.

For elicitor induced resistance experiments, leaves were syringe-infiltrated with 0.5 µM flg22 or nlp20 in water, or water alone as mock control, 24 h prior to *Pst* DC3000 EV infiltration. *Pst* DC3000 EV was then infiltrated into the same spots on the leaves 24 h after the initial treatment. Distal bacterial growth experiment was performed as described previously ^48^, with adjustments. Briefly, *Pst* DC3000 *Avr*Rps4 or EV was syringe-infiltrated into the local part of the leaf with an OD_600nm_ of 0. 01. 48 h after local infiltration, the distal part of the leaf was syringe-infiltrated with *Pst* DC3000 *Avr*Rps4 or EV with an OD_600nm_ of 0.001 and was recorded as day 0. Bacterial growth was then assessed 3 days after distal infiltration.

### Hyaloperonospora arabidopsidis (Hpa) infection assays

To assess *Hpa* growth, six pots per line of 3-week-old Arabidopsis plants were spray-inoculated with a spore suspension at a concentration of 4 x 10⁴ spores/ml, as described previously ^62^.^62^. Pathogen growth was assessed six days after infection. For *Hpa* Emwa1, leaves were stained with Trypan Blue (Sigma) and visualized with optical microscope (objective 20x, Zeiss). Pictures were analysed with ZEN blue software (v. 3.10, Zeiss). For *Hpa* Noco2 growth, spores were counted using a Neubauer chamber (Carl Roth) via optical microscope (objective 20x, Leicha) visualization. Spore density was then calculated and expressed as spores per gram of plant fresh weight (FW) material.

### RNA extraction and RT-qPCR

To measure transcript levels of genes of interest, 4.5-week-old Arabidopsis plants were treated with mock (water), 0.5 µM flg22 or 0.5 µM nlp20 and two leaves per sample were snap-frozen in liquid nitrogen. RNA was extracted using TRIzol™ (Invitrogen™) according to the manufacturer’s protocol. After DNase I treatment (ThermoFisher), 1 µg of total RNA was used for cDNA synthesis using the RevertAid H Minus cDNA Synthesis Kit (ThermoFisher). For Extended Data Figure 6c, 1 µM of the respective elicitor was infiltrated in 4.5-week-old Arabidopsis eaves and harvested after the respective time. RNA was extracted with Nucleo Spin RNA plus kit (Marcherie Nagel). 500 ng of total RNA were used for cDNA synthesis (Thermo RevertAid cDNA synthesis kit).

Real-time quantitative PCR (RT-qPCR) was performed on cDNA samples using iQ SYBR Green Supermix (Bio-Rad) with primers listed in **Supplementary Table 3** on a CFX Connect Real-Time PCR Detection System (Bio-Rad). The obtained Cq values were normalized to the Cq values of the housekeeping genes *UBQ5* or *EF1α* (ΔCt). The ΔΔCt values were calculated relative to wild-type mock treatment, unless differently specified.

### ROS burst assay

For ROS assays, 4 mm diameter leaf discs were obtained from 4-5-week-old Arabidopsis leaves. After washing 3 times with ddH_2_O (30 minutes per wash), the discs were placed in 96-well plates (one disc per well) and incubated overnight at 23 °C covered by aluminium foil. The water was then replaced with a solution containing 20 µM L-012 (Sigma), 2 µg ml^-1^ peroxidase (HRP, Sigma), and 0.5 µM flg22 or nlp20, as described previously ^8^. The elicitor was not added in mock controls. Luminescence was measured using a microplate luminometer (Centro, LB960).

### MAPK phosphorylation assay

4-5-week-old Arabidopsis leaves were syringe-infiltrated with water (mock), 0.5 µM flg22 or 0.5 µM nlp20. After 15 min, leaves were harvested and snap-frozen in liquid nitrogen. Protein extraction was performed as described previously ^63^.^63^. Activated MAPKs were detected using a phospho-specific p44/42 antibody (Cell Signaling Technology) at a 1:5000 dilution. Secondary HRP-conjugated antibodies (Sigma-Aldrich) were applied in the dilution 1:5000. Detection of the signal was performed with enhanced luminescence assays Clarity and Clarity Max (Bio-Rad) using ChemiDoc (Bio-Rad). For loading control, membranes were stained with Ponceau S (Sigma-Aldrich).

### Measurement of ethylene production

Leaves of 5 to 7-weeks-old Arabidopsis plants were cut into pieces (about 0.25 × 0.25 cm) and floated on H_2_O overnight. Three leaf pieces were incubated in a sealed 6.5-ml glass tube with 0.5 ml of H_2_O, and flg22 or nlp20 at the indicated concentrations (**Extended data Figure 6d**). Ethylene accumulation was measured after 4 h by gas chromatographic analysis (GC-14A; Shimadzu) of 1 ml of the air drawn from the closed tube with a syringe.

### Petiole exudates (PeXs) extraction and treatment

Petiole exudates (PeXs) were collected as described previously ^48^, with modifications. Briefly, we used *Pst* DC3000 AvrRps4 at OD_600nm_ 0.01 to inoculate 4-week-old plant leaves, and excised the leaves at 24 hours, maintaining the petiole intact. Ten leaves per genotype/treatment (per each independent experiment) were placed in 1 mM EDTA for 1 h, then washed briefly and placed in ddH_2_O. PeXs were then collected after 48 h and syringe-infiltrated into the local side of leaves. After 24 h, we syringe-infiltrated *Pst* DC3000 AvrRps4 at OD_600nm_ 0.0005 in the distal part of leaves. Counting of bacterial growth was then performed as described above.

### Laser scanning confocal fluorescence microscopy

Analysis of protein subcellular localization after transient expression in *N. benthamiana* was performed at 2 dpi, while in *Arabidopsis* transgenic plants was performed at 3 and 6 h following nlp20 and *Pfo-1* AvrRps4 treatments, respectively. Fluorescence signals in 6 mm leaf discs of transiently expressed proteins were recorded on a laser-scanning confocal microscope (LSM700; Zeiss) and generally under conditions when intensity of only a small fraction of pixels was saturated. Z-stacks were projected with ZEN software (Zeiss). Used objectives were 40× (numerical aperture [NA]: 1.3 oil or 1.2 water) and/or 63× (NA: 1.4 oil or 1.2 water).

### Data processing

No statistical methods were used to predetermine sample size. The experiments were not randomized. The investigators were not blinded to allocation during experiments and outcome assessment. Data plotting and statistical analyses were performed using R Studio (https://www.r-project.org/) or Microsoft Excel. Normality of residuals was assessed with the Shapiro-Wilk test, and homogeneity of variance was assessed with the Fligner-Killeen. When assumptions were met, ANOVA was performed with *aov()*, followed by Tukey’s HSD post hoc test with *TukeyHSD()*. If normality was not achieved, the Kruskal-Walli’s test was used with *kruskal.test()*, with pairwise comparisons using the Wilcoxon post hoc test from the *PMCMRplus* package. For pairwise comparisons, a two-tailed t-test was used for normal distributed data. For boxplots in which the centre line indicates the median, the bounds of the box indicate the 25^th^ and 75^th^ percentiles, and the whiskers indicate 1.5 × the interquartile range between the 25^th^ and the 75^th^ percentile. Graphs aesthetics were adjusted using Adobe Illustrator (v. 28.4.1, Adobe).

## Data availability

The MS-MS proteomics raw data have been deposited to the ProteomeXchange Consortium via the PRIDE partner repository (https://www.ebi.ac.uk/pride/). The AlphaFold3 models, sequencing of the selected CRISPR/Cas9 lines, phylogenetic RaxML files and Genevestigator Affimetrix were deposited in the Zenodo repository (https://zenodo.org/). The datasets are currently private and access can be granted to editor and reviewers upon request.

## Code availability

Computational pipeline and R scripts used in this study were deposited to Zenodo (https://zenodo.org/). The link is currently private and access can be granted to editor and reviewers upon request.

## Acknowledgements

We thank Takaki Makaewa and Ohad Roth for fruitful discussion on the manuscript. We thank Farid El-Kasmi and Jeffery Dangl for providing *sadr1-c2* seeds. This study was supported by the Max Planck Society; J.E.P. and F.L. acknowledge support from iHEAD (NRW Profilbildung ID: PB22-025A). J.E.P. and F.L were further supported by Deutsche Forschungsgemeinschaft (DFG) CRC 1403 - project number 414786233 and Sino-German Mobility grant M-0275.

## Author contributions

F.L. and J.E.P. conceived the study and designed the experiments. F.L., D.L., M.S., J.C., D.J., J.F., J.B., S.C.S., A.H. and Y.H.T. generated materials, performed experiments and/or analysed the data. F.L., J.E.P., D.L., H.N., H.C., L.W., B.K. and T.N. supervised the project. F.L. and J.E.P. wrote the manuscript with input from all authors.

## Extended Data Figures

**Extended Data Figure 1.**
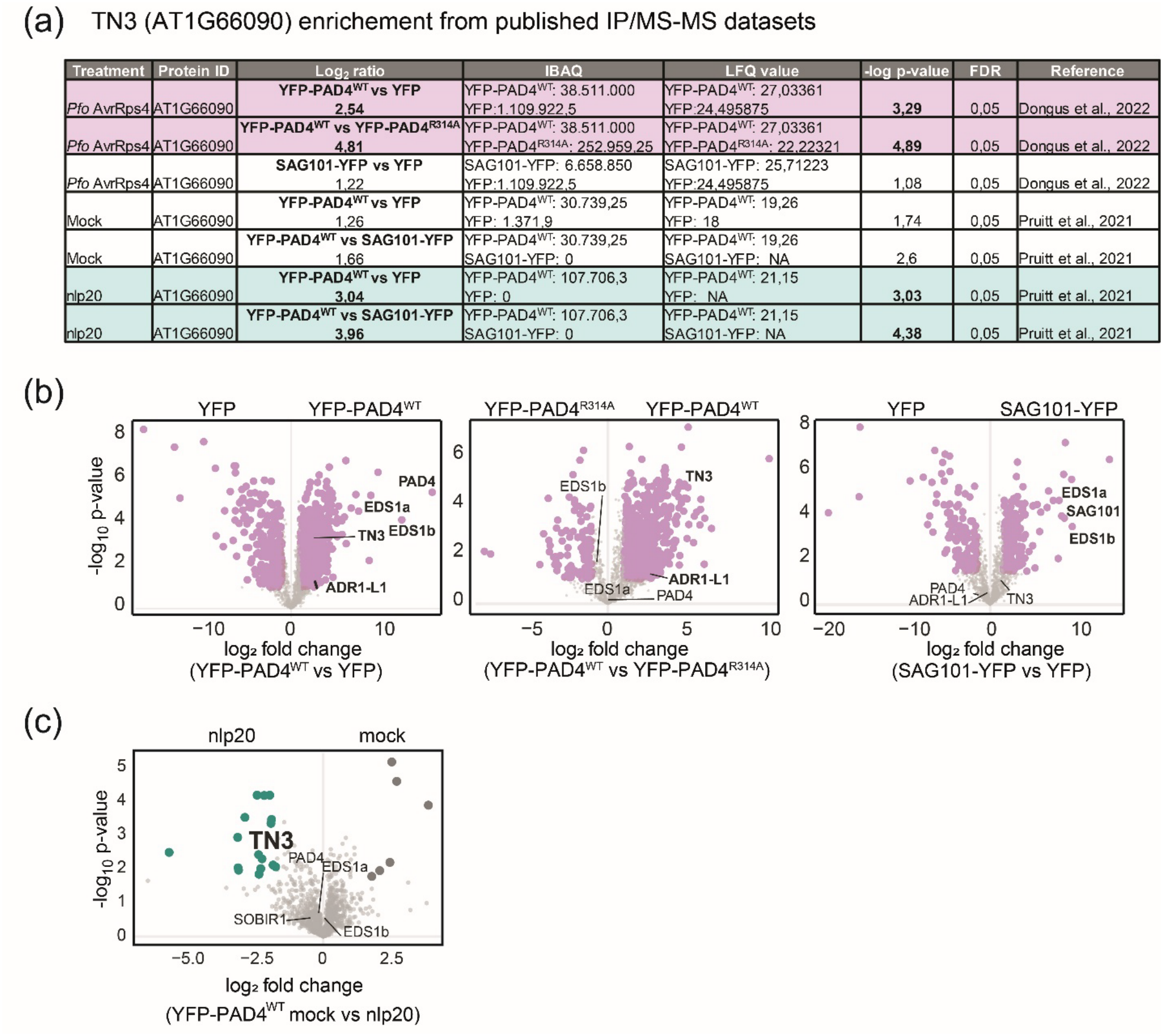
AT1G66090 (TN3) specifically immune-precipitates with YFP-PAD4^WT^, but not SAG101-YFP, YFP-PAD4^R314A^ or YFP, upon immunity activation in *Arabidopsis.* *pad4-sag101* double mutant complemented with YFP–PAD4^WT^, SAG101–YFP or YFP-PAD4^R314A^, and wild-type Col-0 over-expressing YFP-StrepII-3xHA (YFP), were used for IP assays. **(a)** Table represents results previously published^21,24^. The purple and teal colours highlight the conditions where TN3 was found enriched. IBAQ: intensity based absolute quantification; LFQ: label-free quantification; FDR: false discovery rate. **(b)** Volcano plots represent results previously published^24^, showing normalized abundances of proteins detected by MS after IP of total protein extracts. Purple dots indicate enriched proteins (|log_2_(YFP–PAD4^WT^ vs YFP)| ≥ 1; |log_2_(YFP–PAD4^WT^ vs YFP–PAD4^R314A^)| ≥ 1; |log_2_(SAG101-YFP vs YFP)| ≥ 1) using a permutation-based FDR of cut-off 0.05. **(c)** Volcano plots represent results previously published^21^, showing normalized abundances of proteins detected by MS after IP of total protein extracts. Teal dots indicate enriched proteins (|log2(YFP–PAD4^WT^ mock / YFP–PAD4^WT^ nlp20) | ≥ 1) using a permutation-based FDR of cut-off 0.05.

**Extended Data Figure 2.**
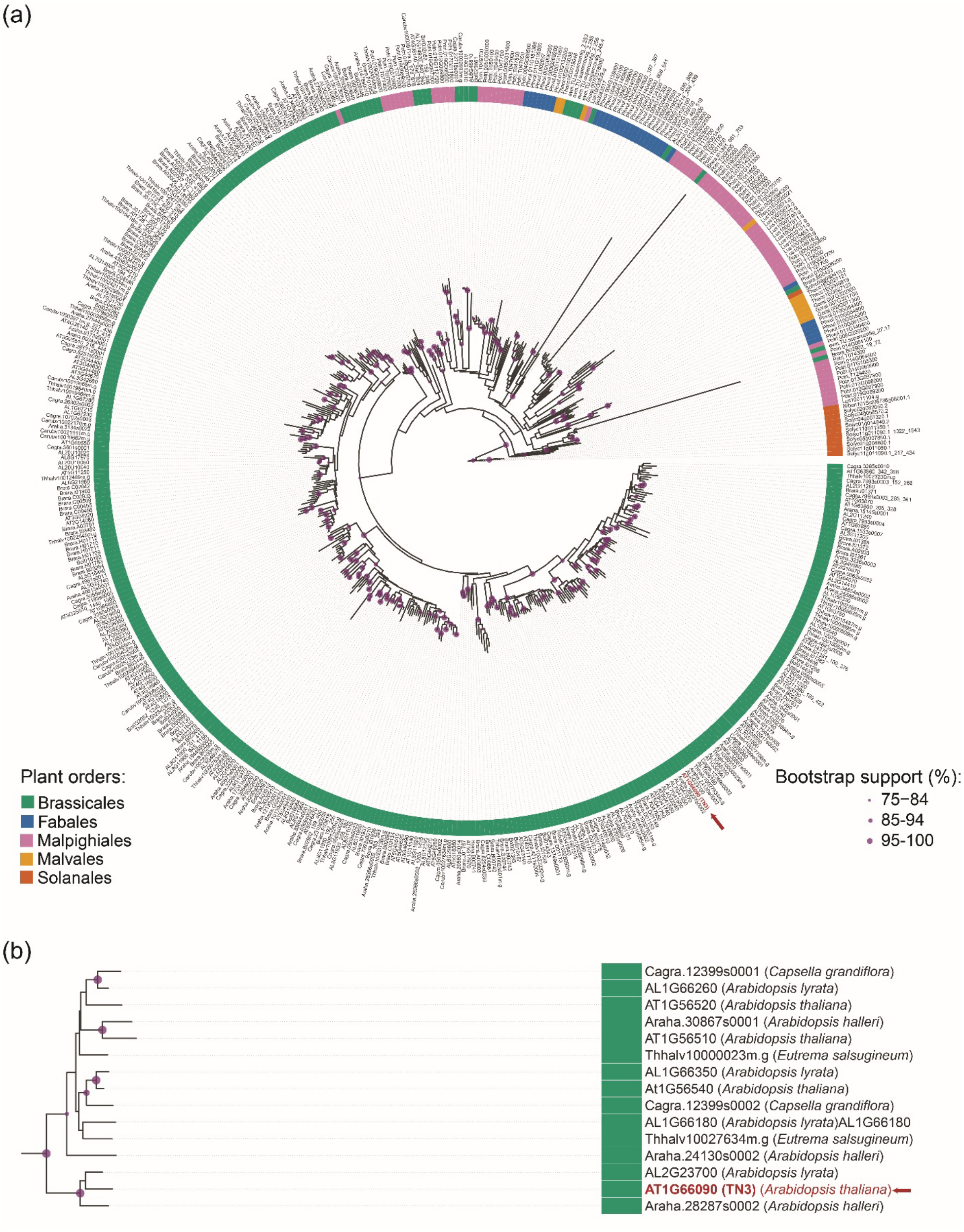
Phylogeny of TN3 in dicot genomes. **(a)** Maximum-likelihood phylogenetic tree of TN3 NB-ARC domain and NB-ARC domains of TN3-like proteins from predicted proteomes of 16 species. Tree was generated using Randomized Axelerated Maximum Likelihood (RAxML) following multiple sequence alignment with the Fast Fourier Transform (MAFFT) algorithm with the Global alignment with Iterative refinement (G-INS-i) option. Small, medium and large circles at internal nodes indicate bootstrap support of 75– 84%, 85–94% and 95–100%, respectively. Bootstrap support values below 75% are not displayed. The outer colored rings indicate the plant orders from which the sequences originate. *Arabidopsis thaliana* TN3 (AT1G66090) is highlighted in red with an arrow. Branch lengths are proportional to the estimated number of amino acid substitutions per site. **(b)** Zoom into TN3 clade.

**Extended Data Figure 3.**
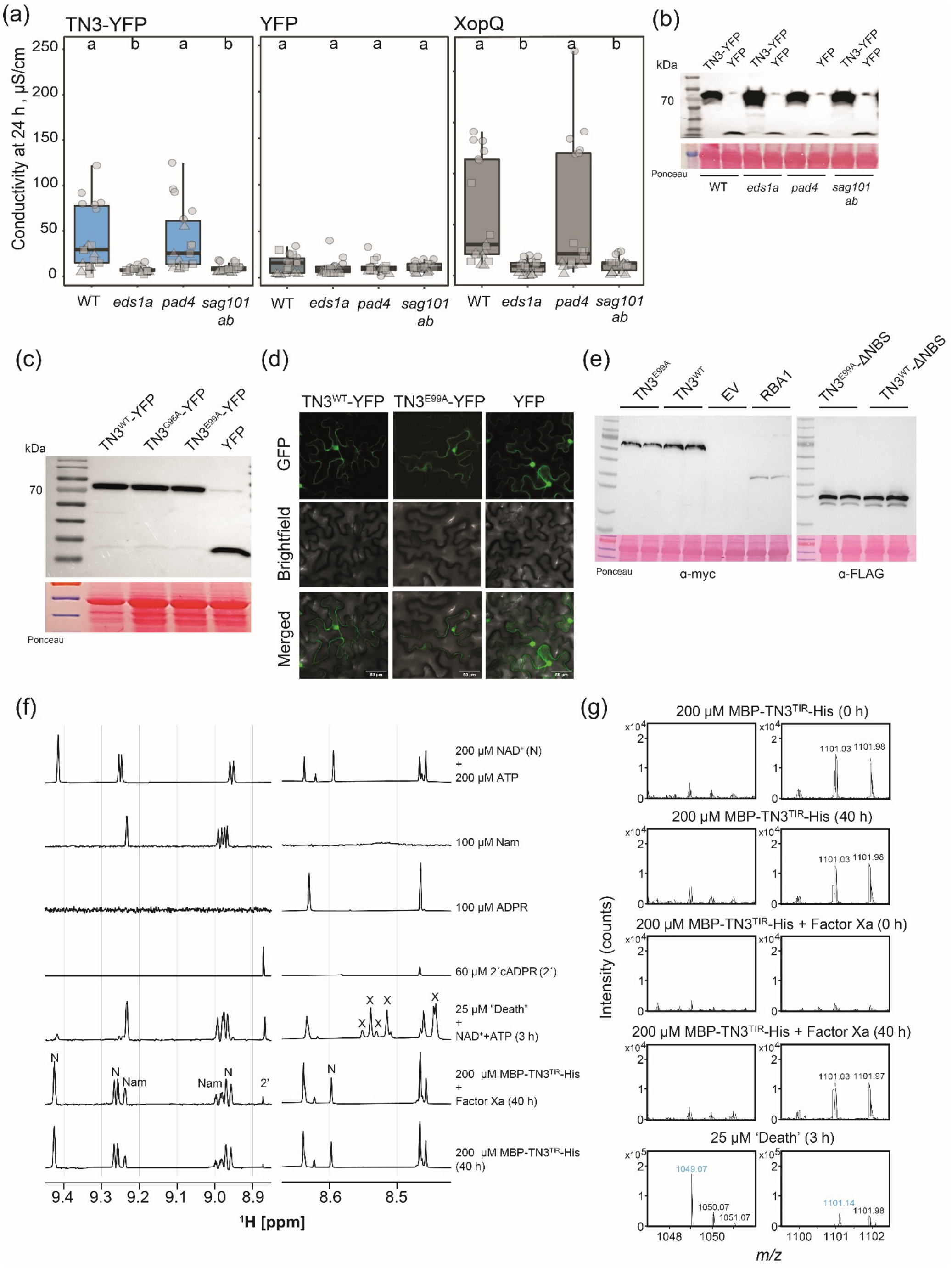
TN3^WT^-YFP induces cell death in a *Nb*EDS1-*Nb*SAG101 dependent manner but shows weak NADase activity. **(a)** Ion leakage assay as a measure of TN3-mediated cell death *in N. benthamiana* EDS1-family mutants at 3 days after infiltration of Agrobacteria expressing 35S::AtTN3^WT^-YFP (TN3-YFP), 35S::YFP (YFP, as a negative control) and 35S::XopQ-myc (XopQ, as a positive control). Genotypes with the same letter code do not show statistically significant differences in ion leakage, according to ANOVA followed by Tukey’s HSD test (p=0.05) (n=18 biological replicates from three independent experiments used as biological replicates. Data-points with the same shape are from one experiment. **(b)** Protein gel blot analysis of TN3-YFP and YFP expressed in the genotypes indicated in panel (a). Ponceau S staining of the membrane served as a loading control. The analysis was performed twice with similar results. **(c)** Protein gel blot analysis of constructs shown in Fig. 2a. Ponceau S staining of the membrane served as a loading control. The analysis was performed three times with similar results. **(d)** Subcellular localization of TN3^WT^-YFP, TN3^E99A^-YFP and YFP in *N. benthamiana epss* leaves at 3 days after infiltration of Agrobacteria expressing the indicated constructs. Similar results were observed in n=9 leaves in three independent experiments. Scale bar = 20 μm. WT: wild type. **(e)** Protein gel blot analysis of constructs shown in Fig. 2b. Ponceau S staining of the membrane served as a loading control. The two bands per each construct represent two independent experiments. **(f)** Representative ^1^H NMR spectra from the 40 h reactions shown in Fig. 2c. A spectrum from the synthetic ‘Death’ TIR protein is included to indicate unique peaks (X) that likely correspond to ADPr-ATP and di-ADPR production. Spectra of nicotinamide (Nam), ADPR, 2’-cADPR (2’) and substrate only controls (NAD^+^ + ATP) are shown. **(g)** MALDI-TOF MS analysis of the reactions shown in Fig. 2c. Regions corresponding to ADPr-ATP ([M+H^+^] m/z 1049.07) and di-ADPR ([[M+H^+^] m/z 1101.14) are shown. Signal intensities are plotted on different scales (10^5^ for the ‘Death’ TIR reaction and 10^4^ for TN3^TIR^ reactions). No changes were observed between 0 and 40 h and neither ADPr-ATP or di-ADPR were detected in TN3^TIR^ reactions.

**Extended Data Figure 4.**
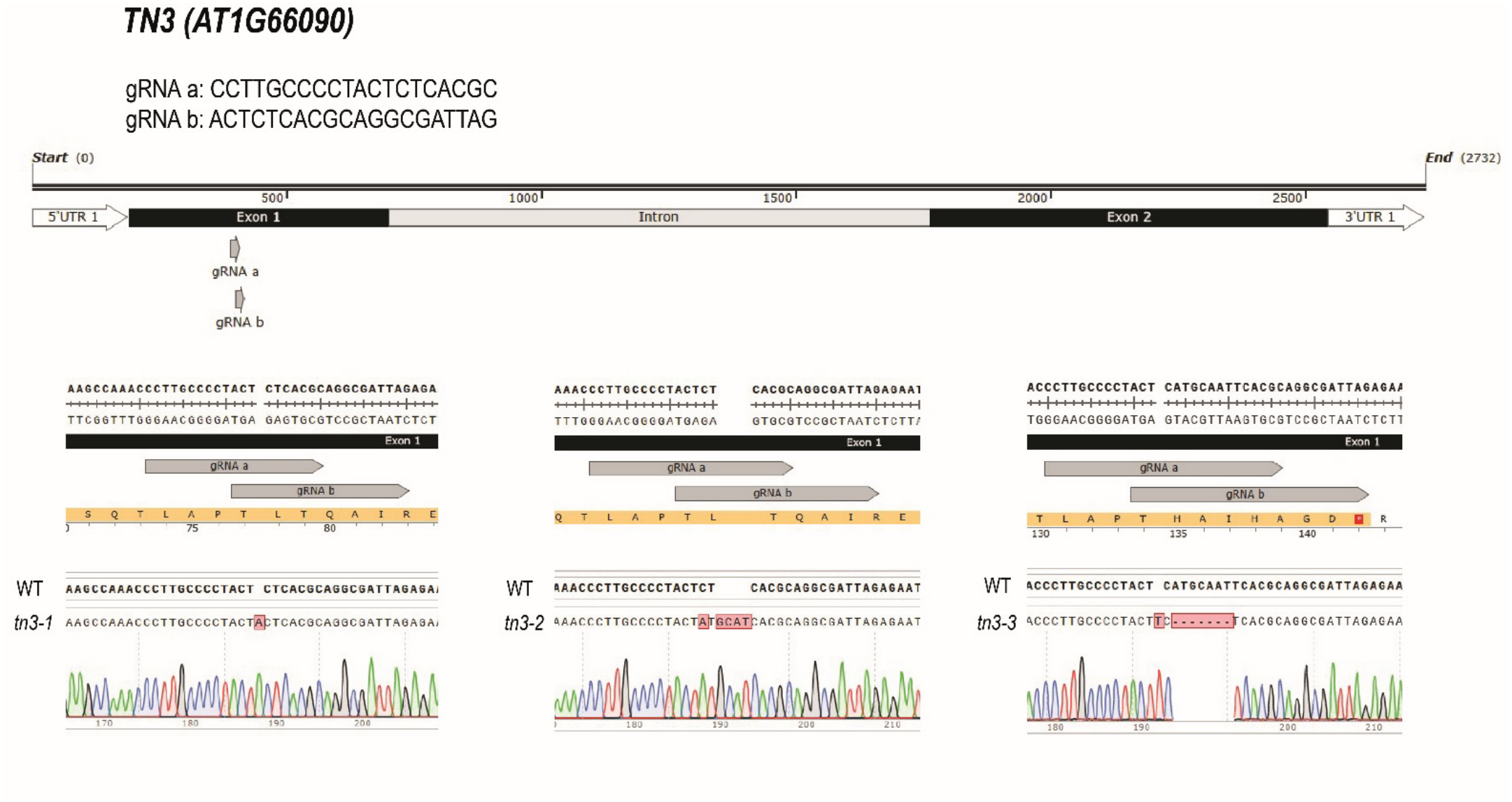
CRISPR mutants generated in this study. TN3 gene structure (upper panel) and sequences (bottom panels) of CRISPR lines generated and used in this study. Gene scheme and sequence alignments were generated using SnapGene software (v. 8.0.2).

**Extended Data Figure 5.**
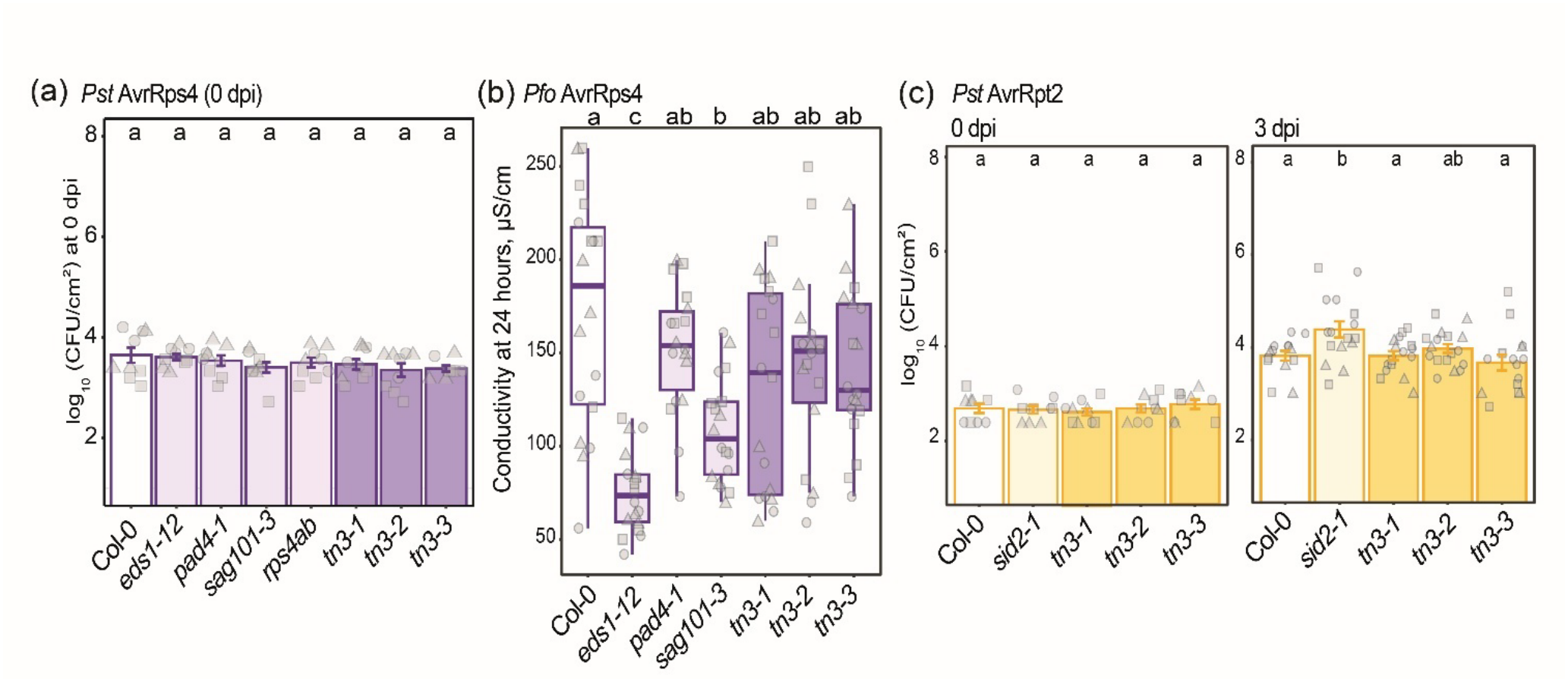
TN3 is not genetically required for EDS1-PAD4-dependent ETI establishment. **(a)** Growth of *Pst* AvrRps4 in leaves of the indicated genotypes at 0 dpi. Leaves of 4.5-week-old plants were syringe-inoculated with bacterial suspensions (OD_600_=0.0005), and bacterial titres were determined as log_10_ colony-forming units (CFUs) per cm^2^ at 0 dpi (n=6 biological replicates in three independent experiments comprising two leaf discs each). Different letters indicate statistically significant differences determined by one-way ANOVA, followed by Tukey’s HSD test (p=0.05). Data-points with the same shape are from one experiment. **(b)** Electrolyte leakage data quantifying cell death in 4.5-week-old plants vacuum-infiltrated with *Pfo* AvrRps4 (OD_600_=0.2) at 24 hpi for indicated genotypes (n=12 biological replicates in three independent experiments comprising two leaf discs each). Different letters indicate statistically significant differences determined by one-way ANOVA, followed by Tukey’s HSD test (p=0.05). Data-points with the same shape are from one experiment. **(c)** Growth of *Pst* AvrRpt2 in leaves of the indicated genotypes at 0 (left panel) and 3 (right panel) dpi. Leaves of 4.5-week-old plants were syringe-inoculated with bacterial suspensions (OD_600_=0.0005), and bacterial titres were determined as log_10_ colony-forming units (CFUs) per cm^2^ at 0 dpi (n=4 biological replicates in three independent experiments comprising two leaf discs each). Different letters indicate statistically significant differences determined by one-way ANOVA, followed by Tukey’s HSD test (p=0.05). Data-points with the same shape are from one experiment.

**Extended Data Figure 6.**
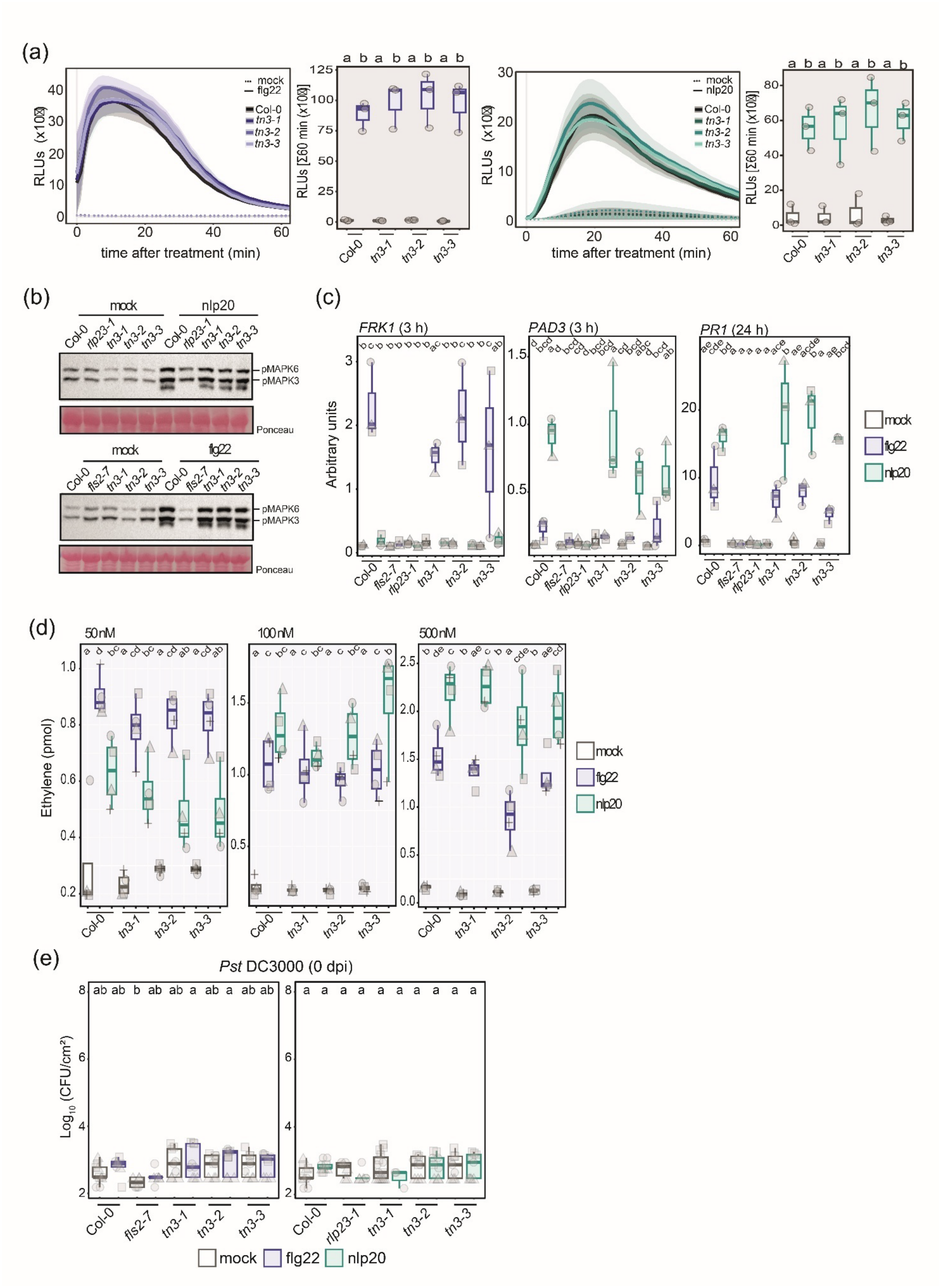
TN3 is not genetically required for flg22- and nlp20-triggered early immune responses. **(a)** Measurement of H_2_O_2_ in leaf discs from 5-week-old plants of the indicated genotypes between 0 and 60 minutes after treatment with mock (DMSO), flg22 (0.1 µM) or nlp20 (0.5 µM). *Left panels*: curves for relative fluorescence units (RFUs). *Right panels*: sum of the area under the curves between 0 and 60 min. Different letters indicate statistically significant differences determined by one-way ANOVA, followed by Tukey’s HSD test (p=0.05). Graphs represent three independent experiments. **(b)** Levels of phosphorylated MAPK3 and MAPK6 (pMAPK3 and pMAPK6) in 4.5-week-old plants of the indicated genotypes after syringe infiltration with mock (DMSO), nlp20 and flg22 (0.5 µM) at 15 min were determined by immunoblot analysis using an anti-p44/42-ERK antibody. Total proteins were detected by Ponceau Red staining, and the Rubisco band is shown. The identity of individual MAPKs, as determined by their mobility, is indicated on the right. Blots are representative of three independent experiments. **(c)** Induction of the PTI-marker genes *flagellin-induced receptor-like kinase 1* (*FRK1*), *phytoalexin deficient 3* (*PAD3*) and *pathogenesis-related protein 1* (*PR1*) was determined in 4.5-week-old plants by RT–qPCR at 3 h (*FRK1* and *PAD3*) and 24 h (*PR1*) after mock (DMSO), flg22 or nlp20 (0.5 µM) syringe infiltration. Arbitrary units (2^-ΔΔCt^) were normalized to *EF-1α* housekeeper gene. Bars indicate mean expression ± s.e.m. (n=9 biological replicates from four independent experiments). Different letters indicate statistically significant differences, determined by Kruskal–Wallis with post-hoc two-sided pairwise comparisons using Wilcoxon rank sum test (p=0.05). Data-points with the same shape are from one experiment. **(d)** Elicitor-induced ethylene production was measured in 5 to 7-week-old plants of the indicated genotypes following 4 h of nlp20 and flg22 treatments at the indicated concentrations. Each graph represents one independent experiment with n=4 per genotype. Different letters indicate statistically significant differences determined by one-way ANOVA followed by Tukey’s HSD test (p=0.05). Data-points with the same shape are from one experiment. **(e)** Growth of *Pst* DC3000 in leaves of the indicated genotypes at 0 dpi. Leaves of 4.5-week-old plants were syringe-inoculated with bacterial suspensions (OD600=0.0005), and bacterial titres were determined as log_10_ colony forming units (CFUs) per cm^2^ at 0 dpi (at least n=12 biological replicates from four independent experiments comprising two leaf discs each). Same letters indicate non-statistically significant differences difference determined by one-way ANOVA followed by Tukey’s HSD test (p=0.05). Data-points with the same shape are from one experiment.

**Extended Data Figure 7.**
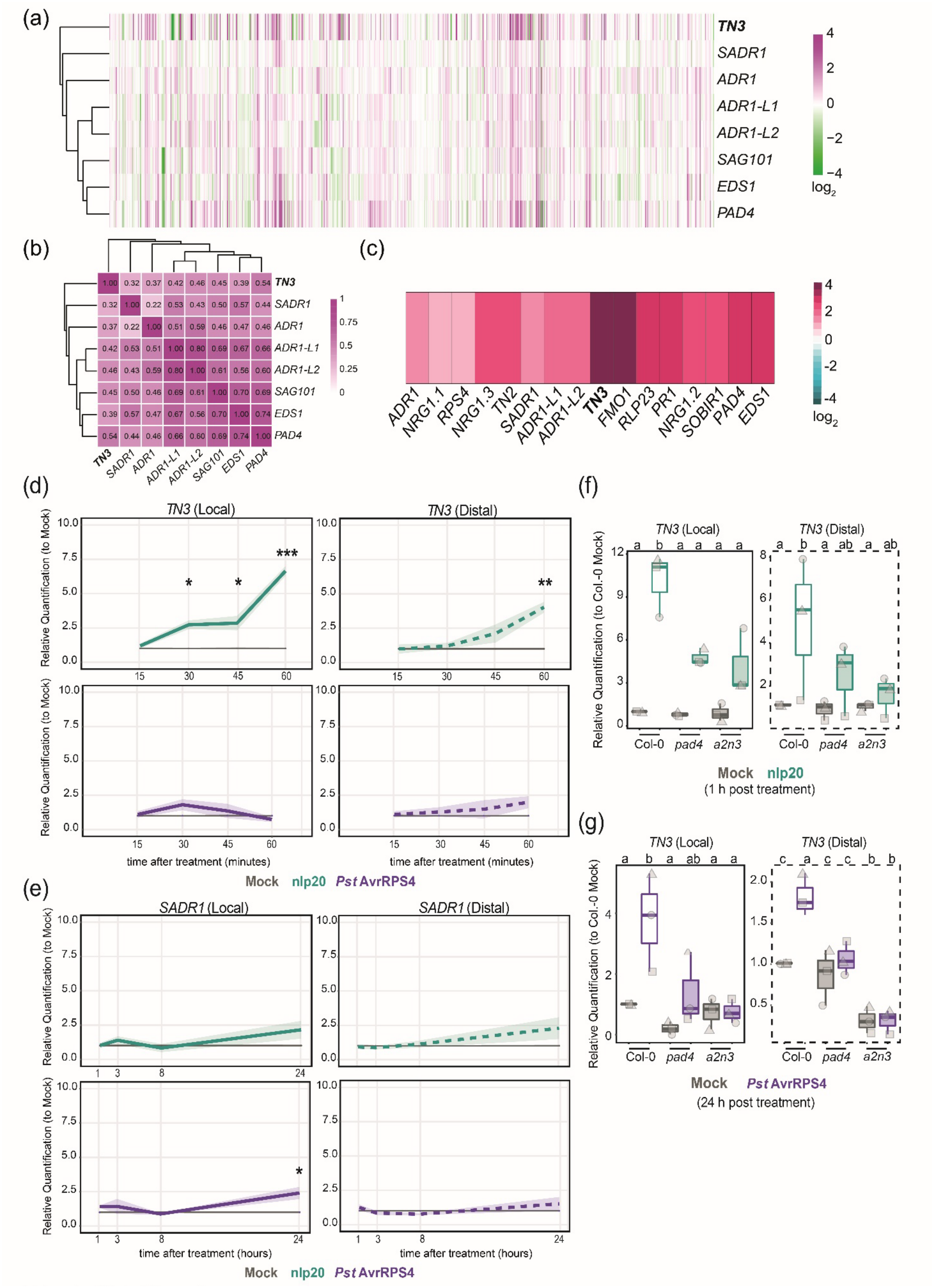
*TN3* expression profile in local and distal tissues is dependent on *PAD4* and *helper-NLRs*. **(a)** Transcriptional response profiles of *TN3* and selected immune signalling genes across *Arabidopsis* perturbations. Heatmap of transcriptional changes across 904 perturbations retrieved from Genevestigator^45^ (v3 Affymetrix Arabidopsis dataset). Green and magenta indicate transcriptional downregulation and upregulation, respectively, and white indicates no change. Genes were hierarchically clustered using Pearson correlation distance (1 − r) and average linkage. **(b)** Pairwise Pearson correlation coefficients (r) between gene transcriptional response profiles across the same perturbations from panel (a). Magenta intensity indicates the strength of positive correlation. Gene ordering follows the hierarchical clustering in panel (a). **(b)** Heatmap based on previously published bulk RNAseq^46^, showing fold induction of indicated genes compared to relative mock treatment (log_2_). SAR: gene induction in systemic tissues (2^nd^ leaves), following *Psm* local infection at 2 dpi. **(c)** and **(d)** Induction of *TN3* **(c)** and SADR1 **(d)** in 5-week-old Col-0 plants, treated as indicated in Fig. 4a. *TN3* transcript levels were determined by RT-qPCR at the indicated time-points (x-axis). Relative expression was normalized to *UBQ5* and set to mock samples. Shades in the line-plot indicate mean expression ± S.D. (n=9 biological replicates from three independent experiments). Asterisks indicate statistically significant differences according to Student t-test. ***: P≤ 0.0005 **: P≤ 0.005; *:P≤0.05. **(e)** and **(f)** Induction of *TN3* in 5-week-old *pad4-1* and *a2n3* mutant plants. Transcript levels were determined by RT-qPCR at 3 h after mock (DMSO), **(e)** nlp20 (0.5 µM) or **(f)** *Pst* AvrRps4 treatments at the indicated time-points. Relative expression was normalized to *UBQ5* and set to Col-0 mock samples. Bars indicate mean expression ± s.e.m. (n:3 biological replicates from three independent experiments). Different letters indicate statistically significant differences determined by one-way ANOVA followed by Tukey’s HSD test (p=0.05). Data-points with the same shape are from one experiment.

**Extended data Figure 8.**
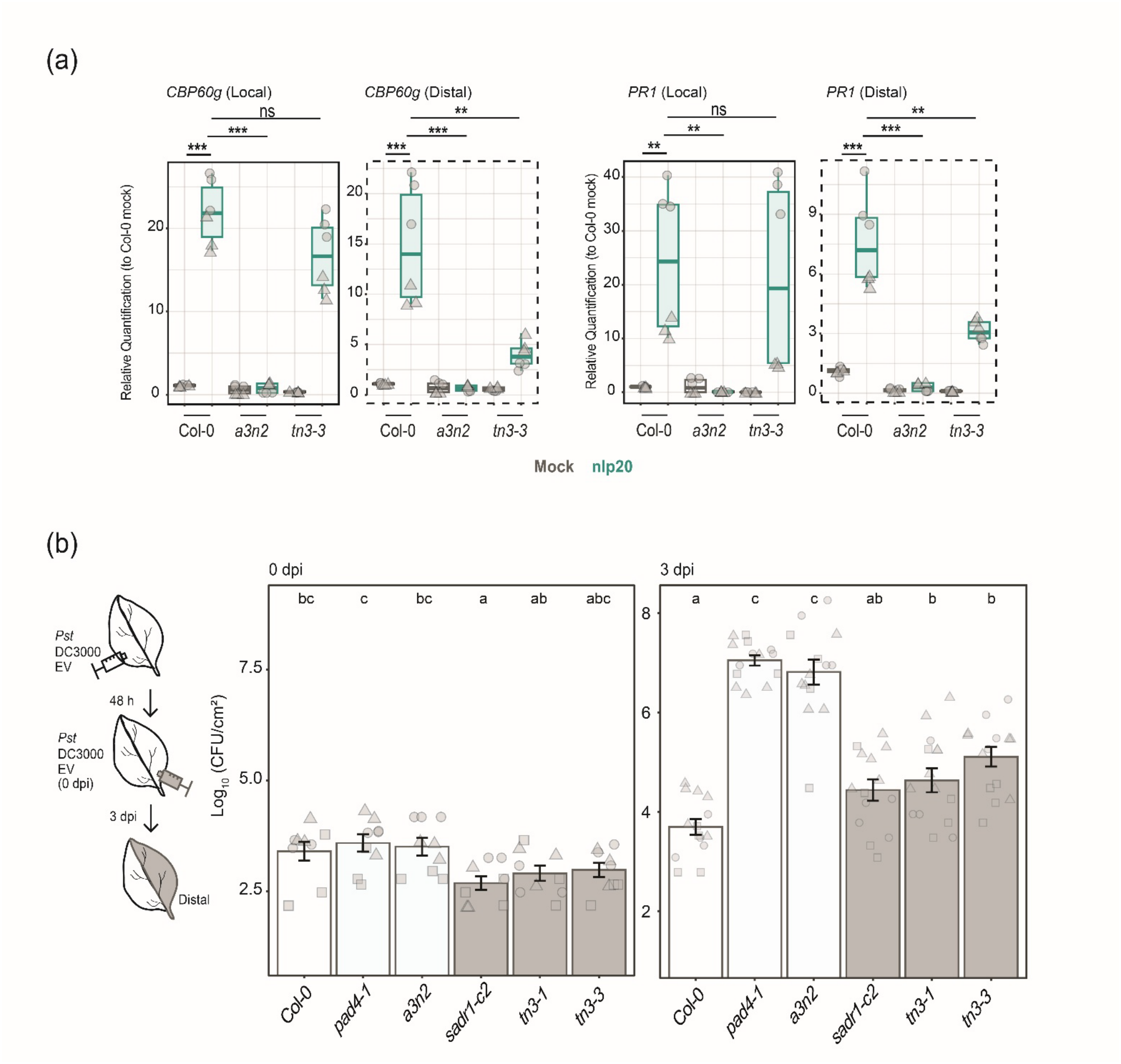
*tn3* mutants are defective in distal resistance. **(a)** Induction of *CBP60g* and *PR1* in 5-week-old plants of the indicated genotypes. Transcript levels were determined by RT-qPCR at 24 h after mock (DMSO) and nlp20 (0.5 µM) treatments as indicated in Fig. 4a. Relative expression was normalized to *UBQ5* and set to Col-0 mock samples. Bars indicate mean expression ± s.e.m. (n=6 from two independent experiments). Different letters indicate statistically significant differences, determined by one-way ANOVA followed by Tukey’s HSD test (p=0.05). Data-points with the same shape are from one experiment. **(b)** *Left panel*: Experimental design. *Right panels*: Growth of *Pst* DC3000 in systemic tissues of the indicated genotypes. Leaves of 5-week-old plants were syringe-inoculated with bacterial suspensions as indicated in the left panel, and bacterial titres were determined as log_10_ colony-forming units (CFUs) per cm^2^ at 0 (left) and 3 (right) dpi (n=12 biological replicates in three independent experiments comprising two leaf discs each). Different letters indicate statistically significant differences, determined by one-way ANOVA followed by Tukey’s HSD test (p=0.05). Datapoints with the same shape are from one experiment.

**Extended data Figure 9.**
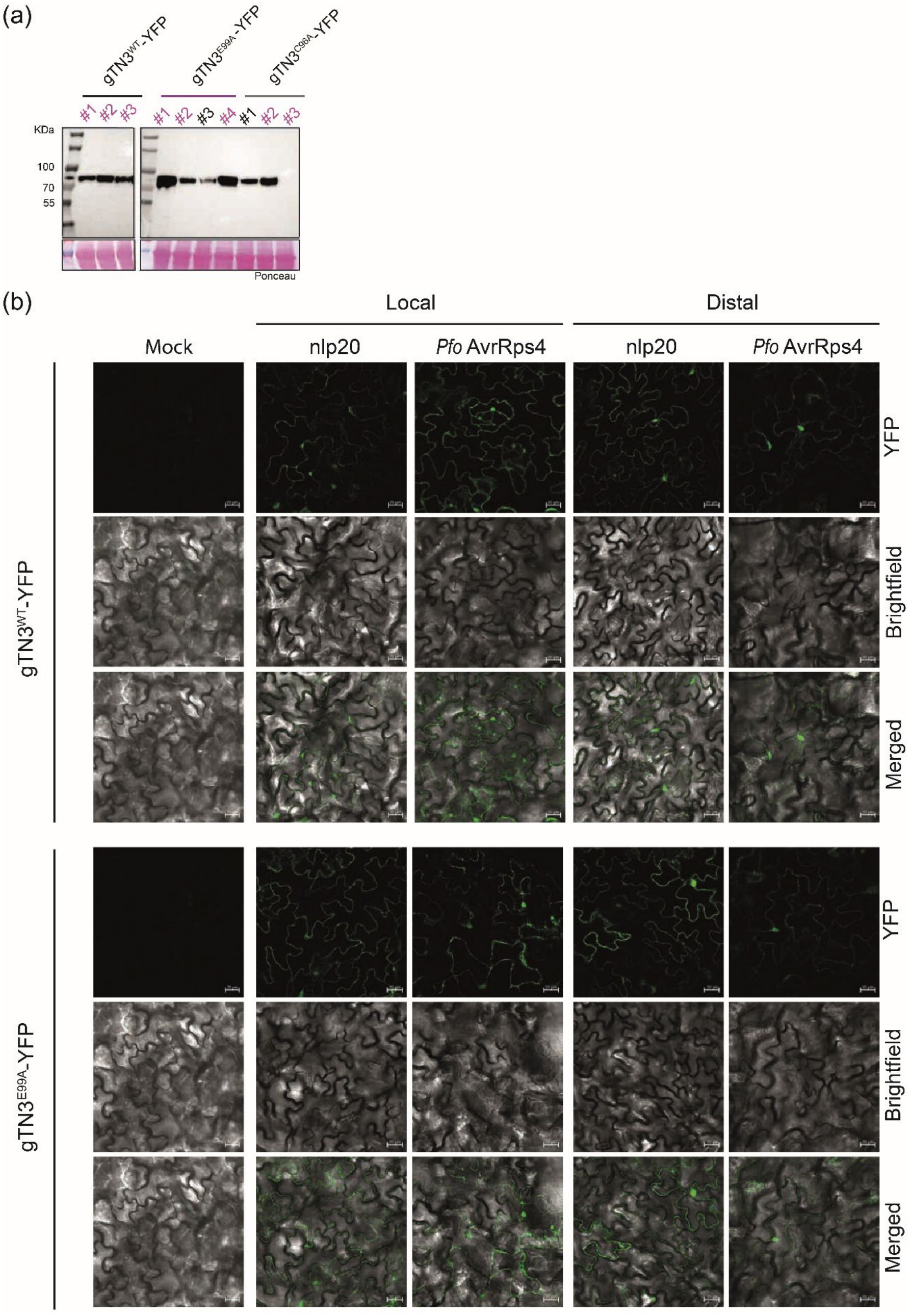
gTN3-YFP expression and localization in transgenic lines used in this study. **(a)** Levels of gTN3-YFP in 4.5-week-old plants of the indicated transgenic lines treated with nlp20 (0.5 µM) for 3 hours were determined by immunoblot analysis using an anti-GFP antibody. Total proteins were detected by Ponceau Red staining, and the Rubisco band is shown. Blots are representative of one independent experiment (n:3 leaves per genotype). All transgenics lines were generated in *tn3-1* background, except gTN3^WT^-YFP #3 (in *tn3-2* background). Lines used in the experiments are indicated in magenta. **(b)** Subcellular localization of gTN3^WT^-YFP #1 and TN3^E99A^-YFP #1 in transgenic *Arabidopsis* plants. 4.5-week-old plants were syringe-infiltrated with either mock (DMSO), nlp20 (0.5 µM) or *Pfo* AvrRps4 (OD_600_= 0.2) for 3 or 6 hours, respectively. Similar results were observed in n=6 leaves in three independent experiments. Scale bar = 20 μm.

**Extended data Figure 10.**
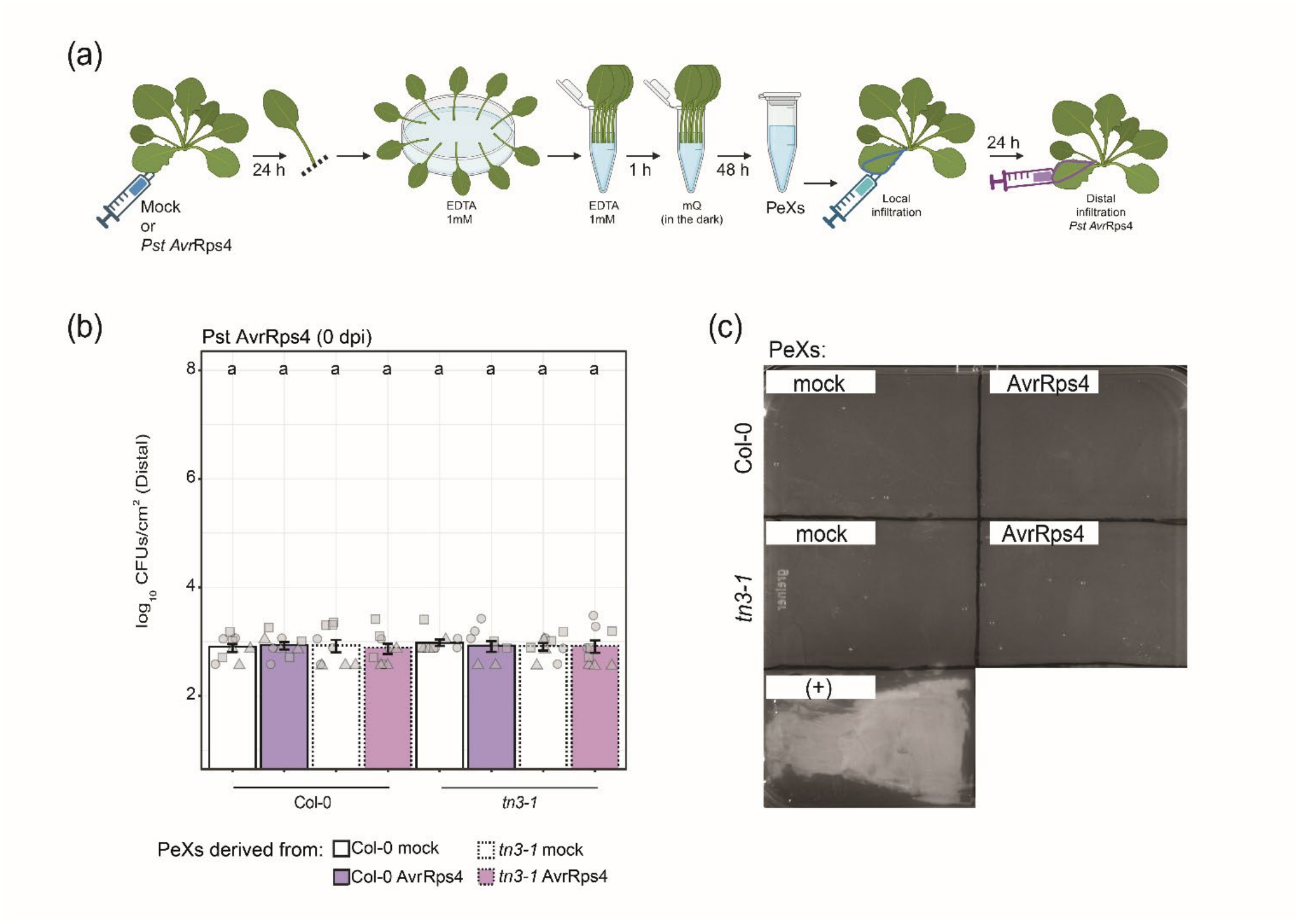
**(a)** Experimental design for petiole exudates (PeXs) extraction and treatment. Figure was generated using Biorender.com. **(b)** Growth of *Pst* AvrRps4 in distal tissues in 5-week-old Col-0 and *tn3-1* plants pre-treated with petiole exudates (PeXs) collected from Col-0 and *tn3-1* after mock or *Pst* AvrRps4 (OD_600_=0.0005) treatment. Bacterial titres were determined as log_10_ colony forming units (CFUs) per cm^2^ at 0 dpi (n=9 biological replicates in three independent experiments comprising two leaf discs each). Asterisks indicate statistically significant differences according to Student t-test. ***: P≤ 0.0005; *:P≤ 0.05; ns: non-significant. Data-points with the same shape are from one experiment. **(c)** Pictures of plated PeXs used for the assay shown in Fig. 5a. 50 µl of the indicated PeXs were plated on agar NYGA plates supplemented with Rif+Kan antibiotics to assess the presence or absence of *Pst* AvrRps4. + = 10 µl *Pst* AvrRps4 liquid active culture (OD_600_=0.1). Plates were grown 3 days at 28 °C before taking the pictures. Pictures represent 3 independents experiments with similar results.

