## Supplementary Information for "*Arabidopsis* TIR-NB protein TN3 mediates distal immune responsiveness"

```
Consensus  - - - - - - - - - - - - - - - - - - - - - - - - - - - - - -
TN3        - - - - - - - - - - - - - - - - - - - - - - - - - - - - - -
RPP1       - - - - - - M G S A M S L G C S K R K A T N Q D V D S E S R  24
RPS4       - - - - - - - - - - - - - - - - - - - - - - - - - - - - - -
TN2        - - M Y - - - - - - - - - - - - - - - - - - - - - - - - - -  2
TN13       M D S Y F F L G T V V V V A L A I Y T L L G T I S F M V Y R  30
RBA1       - - - - - - - - - - - - - - - - - - - - - - - - - - - - - -
TX14       - - - - - - - - - - - - - - - - - - - - - - - - - - - - - -
```

```
Consensus  - - - - - - - - - - - - - - - - - - - - - - - - - - - - - -
TN3        - - - M A A S T S S S S S S - - - - - - - - - - - - - - - -  11
RPP1       K R R K I C S T N D A E N C R F I Q D E S S W K H P W S L C  54
RPS4       - - - - - - - - - - - - - - - - - - - - - - - - - - - - - -
TN2        - - - - - - - - - - - - - - - - - - - - - - - - - - - - - -  2
TN13       K F R L H Q E K N N I S S C - - - - - - - - - - - - F S F -  47
RBA1       - - - - - - - - - - - - - - - - - - - - - - - - - - - - - -
TX14       - - - - - - - - - - - - - - - - - - - - - - - - - - - - - -
```

```
Consensus  - - - - - - - - - - X X S S S X S X X S X X X X - - - - X X
TN3        - - - - - - - - - - - S S S S L S S P S P C T - - - - - W R  25
RPP1       A N S V V N D T K D T K S S A L S L P S P P T S V S R I W K  84
RPS4       - - - - - - - - - - M E T S S I S T V E D K P - - - - - P Q  15
TN2        - - - - - - - - - - - S S S S S S S A T P - - - - - - - Q K  14
TN13       - - - - - - - - - - - - S S C F S F S S S S S T S S P G R K  65
RBA1       - - - - - - - - - - M T S V S P - R Y R N V P V - - - - - -  13
TX14       - - - - - - - - M A I A S S S P S S S S N V S V I P - - T G  20
```

```
Consensus  X Q V F X S F R G X D X R X X F X S H L X X X L X X X G I X
TN3        Y M T F T S F H G P D V R N T F L S H L R K Q F N T N G I T  55
RPP1       H Q V F P S F H G A D V R K T I L S H I L E S F R R K G I D  114
RPS4       H Q V F I N F R G A D L R R R F V S H L V T A L K L N N I N  45
TN2        F D V F L S F R G K D T R R T F I S F L Y K E L I E M G I R  44
TN13       H Q V F P S F H G A D V R K S F L S H I M K E F K S K G I D  95
RBA1       P K V F L S F R G E E I R H G F I S H L A D A L E R Y G I M  43
TX14       P Q V F I S F R G K E L R K G F I S F L V P A L K K K N I N  50
```

```
                             BB-loop
Consensus  X F I D X - X X X R G X X L X X X L X X A I X E S K I A X V
TN3        M F D D Q - R M E R S Q T L A P T L T Q A I R E S K I Y I V  84
RPP1       P F I D N - N I E R S K S I G H E L K E A I K G S K I A I V  143
RPS4       V F I D D - Y E D R G Q P L - D V L L K R I E E S K I V L A  73
TN2        T F K D D V E L Q S G R R I A S D L L A A I E N S K I A V V  74
TN13       I F I D K - D I K R G K S I G P E L T E A I R G S R V A I V  124
RBA1       F I I D K - D E Q R G N D L - T S L L L R I K E S K V A L V  71
TX14       V F I D E - H E V R G K D L - I S L F R R I G E S K I A L V  78
```

| | | |
|---|---|---|
| **Consensus** | **I X S X N Y A X S X W C L D E L X X I X X C X X X X X X X V** | |
| TN3 | L L S K N Y A S S S W C L D E L L E I L N C K E K R G Q R V | 114 |
| RPP1 | L L S K N Y A S S S W C L D E L A E I M K C R E L L G Q I V | 173 |
| RPS4 | I F S G N Y T E S V W C V R E L E K I K D C T D E G T L V A | 103 |
| TN2 | I I S K N Y S A S P W C L Q E L V M I M D V E K K G S I I V | 104 |
| TN13 | F L S R K Y A S S S W C L N E L A L I M K C R K E L G L T V | 154 |
| RBA1 | I F S S R F A E S R F C M D E I V K M K E C V D E R K L L V | 101 |
| TX14 | I F S E G Y T E S K W C L D E L V Q I K K C V D Q K K I I A | 108 |

C96 E99

| | | |
|---|---|---|
| **Consensus** | **M P I F Y X V X P X D V R X Q T G X F G X X F X X X X X X -** | |
| TN3 | M T I F Y G V N P S D V R K Q T G E F G I A F N E T C A R - | 143 |
| RPP1 | M T I F Y E V D P T D I K K Q T G E F G K A F T K T C K G - | 202 |
| RPS4 | I P I F Y K L E P S T V R D L K G K F G D R F R S M A K G - | 132 |
| TN2 | M P I F Y N V E P A H V R R Q I E Q V A K Q F R K H E G R - | 133 |
| TN13 | M T L F Y D L D P T D V R K Q T G D F G M A F K E T C K G - | 183 |
| RBA1 | I P I F Y K V R A R D V S G R T G D F G K K F W A L A Q K - | 130 |
| TX14 | I P I F Y K L D P A V V K G L K G K F G D K F R D L I E R Y | 138 |

| | | |
|---|---|---|
| **Consensus** | **- X X X E X X X X W X X A L X X V X X I X G X X X X X - - X** | |
| TN3 | - K T E E E R R K W S H A L T C V G N I T G V H V Q D - - R | 170 |
| RPP1 | - K T K E Y V E R W R K A L E D V A T I A G Y H S H K - - W | 229 |
| RPS4 | - D - - E R K K K W K E A F N L I P N I M G I I I D K - - K | 157 |
| TN2 | - E N Y E T V V S W R Q A L T N L A S I S G H C S R D - - C | 160 |
| TN13 | - K T K D E I G R W R H A L E E V A K I A G Y H S S I - - W | 210 |
| RBA1 | - S R G C Q I K E W M E A L E C I S N K M G L S L G D - - G | 157 |
| TX14 | H H E P E R Y Q K W T E A L T S V S R T F A L C L P E H S D | 168 |

| | | |
|---|---|---|
| **Consensus** | **X X E A D X I X X I X K X V S X X L X X X T - P S X X X X -** | |
| TN3 | D D E A N M I E K I A T D V S E K L N A - T - E S K D F D - | 197 |
| RPP1 | R N E A D M I E K I A T D V S N M L N S F K - P S R D F N - | 257 |
| RPS4 | S V E S E K V N E I V K A V K T A L T G I P - P E G S H N - | 185 |
| TN2 | E D D S K L L D E I T K R I S D M L F S V T P P S E S I N - | 189 |
| TN13 | D N E A D M I G I V T T D I S N T L N I S T - P S S D F S - | 238 |
| RBA1 | R S E A D F I K E I V K E V E R V L A T F T - S E D T E D H | 186 |
| TX14 | K S E K D F I R S I I K E V K K A L S N I S - R E R N G D - | 196 |

| | | |
|---|---|---|
| **Consensus** | **- - X X V G X - - - - - - - - - - - - - - - - - - - - X X X** | |
| TN3 | - - E M V G I - - - - - - - - - - - - - - - - - - - - K A H | 205 |
| RPP1 | - - G L V G M - - - - - - - - - - - - - - - - - - - - R A H | 265 |
| RPS4 | - - A V V G A L G N S N A G T S S G D K K H E T F G N E Q R | 213 |
| TN2 | - - N Q L G F - - - - - - - - - - - - - - - - - - - - D A R | 197 |
| TN13 | - - D L V G M - - - - - - - - - - - - - - - - - - - - E D H | 246 |
| RBA1 | H C Q T V K L - - - - - - - - - - - - L K G L V - - - V G C | 201 |
| TX14 | - - - - - - - - - - - - - - - - - - - - R E E I - - - D D C | 203 |

```
Consensus  X X X L E X X L X L D X X X - V R X X - - G I X G X P G I G
TN3        L T K I E S L L S L D Y D K - V K I V - - G I S G P A G I G  232
RPP1       M D M L E Q L L R L V L D E - V R M I - - G I W G P P G I G  292
RPS4       L K D L E E K L D R D K Y K G T R I I - - G V V G M P G I G  241
TN2        M K E L Y P L L D L D S N E G V R V V - - G I W A R G G N G  225
TN13       M K K L E R M L Y L D L N D - V R M I - - G I W G P P G I G  273
RBA1       L A H Q E L P L V L V F T Q V Y Y Y V K F S I F F I E E I F  231
TX14       F V V S E R K L T T - - - - - - - - - - - D M Y D T P E V S  222
```

**P-loop/WalkerA**

**P-loop/WalkerA**

```
Consensus  K S T X A R - - - - - - - - - X L X X X X X X X F X X X X X
TN3        K S T I A R - - - - - - - - - A L H N L L S S S F H L S C F  253
RPP1       K T T I A R - - - - - - - - - F L F N Q V S D R F Q L S A I  313
RPS4       K T T L L K - - - - - - - - - E L Y K T W Q G K F S R H A L  262
TN2        R S A L A R - - - - - - - - - Y V Y Q K I F K K F Q S H C F  246
TN13       K T S I A R - - - - - - - - - V L F R K H S D S F D L S V F  294
RBA1       S S C F R K - - - - - - - - - - - - - - - - - - - - - - - -  237
TX14       T S T M R K V S S N N G V G V G T F K S Q K P N F D D E - -  250
```

```
Consensus  X X X X X X - - - X P - - X X X X X X X L X X L X X X L L X
TN3        M E N L I S - Q S N P H S S L E Y S S K L S - L Q E Q L L S  281
RPP1       M V N I K G C Y P R P - C F D E Y S A Q L Q - L Q N Q M L S  341
RPS4       I D Q I R V - - - - - - - - K S K H L E L D R L P Q M L L G  284
TN2        L E N V K G - - - I P - - - - - H D C Q M S N L R D E F L I  268
TN13       M E T V K G - Y T R P G C S D E H G L K L H - L Q Q Q F L S  322
RBA1       - - - - - - - - - - - - - - - - - G F V L K P C K E D L Q I  250
TX14       - - - - - - - - - - - - - D D D G D S L L K A L V A K L V A  267
```

```
Consensus  X X X X X X X X X X X X L G X X X X R L X X X X V L - - - X
TN3        Q V L N E K D I R I R H L G A I Q E R L H D Q R V L - - - I  308
RPP1       Q M I N H K D I M I S H L G V A Q E R L R D K K V F - - - L  368
RPS4       E L S K L N H P H V D N L K D P Y S Q L H E R K V L - - - V  311
TN2        R I Q G G Y S - R M K T S G L I K K R L M S Q K V L - - - L  294
TN13       Q I F N Q K D V E V P H L G V V Q D R L R D K R V L - - - V  349
RBA1       N S I S I P G I D L E N F K N M M Q Q A M Y E - - - - - - -  273
TX14       S T T S I V A A Y A E - - - - - L Q R A H S D A I Q A A E T  292
```

**Walker B (D312, D313)**

```
Consensus  V L D D V X X L X Q L X A L A X X X X W X - - - G P G S R X
TN3        I L D D V T S L E Q L E V L A N - I K W Y - - - G P G S R I  334
RPP1       V L D E V D Q L G Q L D A L A K E T R W F - - - G P G S R I  395
RPS4       V L D D V S K R E Q I D A L R E I L D W I K E G K E G S R V  341
TN2        V A N N V D K L E Q L D A L A E Y F N C F - - - G P G S I V  321
TN13       V L D D V D Q S A Q L E A M A K E N K W F - - - G P G S R I  376
RBA1       - - - - - - - L N Q M - - L L Q S L - - - G N I D P H R D V  291
TX14       V V V D V K T L S E L - - I R S S N G G G G G S G S G S G S  320
```

```
Consensus  X I X T Q D X X X L X X X G I X X X Y X V X X X X X X X X X
TN3        I V I T K K K D I L V Q H G I C D I Y H V G F P T D A D A L  364
RPP1       I I T T E D L G V L K A H G I N H V Y K V G Y P S N D E A F  425
RPS4       V I A T S D M S L T N G L - V D D T Y M V Q N L N H R D S L  370
TN2        L I T T Q D K Q L L V A F G I K V V Y E V E - - - - - - - -  343
TN13       I I T T Q D R R L L K A H G I K D V Y K V D L P P P D D A F  406
RBA1       A F E N Q P Q D - - - - - - - - - - - - - - - - - - - - - -  299
TX14       S L E N Q P R - - - - - - - - - - - - - - - - - - - - - - -  327
```

```
Consensus  X X F C X X A F - - X X X X P - X X X X X X X X X X X X X X
TN3        K I F C L S A Y - - R Q T S P - P D G S M K I H E C E M F I  391
RPP1       Q I F C M N A F - - G Q K Q P - H E G F D E I A R E V M A L  452
RPS4       Q L F H Y H A F I D D Q A N P Q K K D F M K L S E G F V H Y  400
TN2        - - - C L R C F - - - - - - - - - - - - - - - - - - - - - -  348
TN13       Q I F C M Y A F - - G K T S P - K H G F E E L A W E A T Y L  433
RBA1       - - - - - - - - - - - - - Q P - - - - - - - - - - - - - - -  301
TX14       - - - - - - - - - - - - - - - - - - - - - - - - - - - - - -  327
```

**GLPL-like**

```
Consensus  X - - X X X P X X L X X X G X X X X X X S - - - - - - - - -
TN3        K I C G N L P L H L H V L G S A L R G R S - - - - - - - - -  412
RPP1       A - - G E L P L G L K V L G S A L R G K S K P E W E R T L P  480
RPS4       A - - R G H P L A L K V L G G E L N K K S M D H W N S K M K  428
TN2        - - - - - - - - - - - - - - - - - - - - - - - - - - - - - -  348
TN13       S - - G I H P S G I K S M G S Y F R K M S K P E W V N A L Q  461
RBA1       - - - - D S P I A L - - - - - - - - - - - - - - - - - - - -  307
TX14       - - - - - - - - - - - - - - - - - - - - - - - - - - - - - -  327
```

```
Consensus  - - - - - - - - - - - - - - - - - - - - - - - - - - - - - -
TN3        - - - - - - - - - - - - - - - - - - - - - - - - - - - - - -  412
RPP1       R L K T S L D G K I G S I I Q F S Y D A L C D E D K Y L F L  510
RPS4       K L A Q S P S P N I V S V F Q V S Y D E L T T A Q K D A F L  458
TN2        - - - - - - - - - - - - - - - - - - - - - - - - - - - - - -  348
TN13       R L R T S - - - - - - - - - - - - - - - - - - - - - - - - -  466
RBA1       - - - - - - - - - - - - - - - - - - - - - - - - - - - - - -  307
TX14       - - - - - - - - - - - - - - - - - - - - - - - - - - - - - -  327
```

```
Consensus  - - - - - - - - - - - - - - - - - - - - - - - - - - - - - -
TN3        - - - - - - - - - - - - - - - - - - - - - - - - - - - - - -  412
RPP1       Y I A C L F N K E S T T K V E G L L G K - - - - F L D V R Q  536
RPS4       D I A C - F R S Q D K D Y V E S L L A S S D L G S A E A M S  487
TN2        - - - - - - - - - - - - - - - - - - - - - - - - - - E V R Q  352
TN13       - - - - - - - - - - - - - - - - - - - - - - - - - - - - - -  466
RBA1       - - - - - - - - - - - - - - - - - - - - - - - - - - - - - -  307
TX14       - - - - - - - - - - - - - - - - - - - - - - - - - - - - - -  327
```

| | | |
|---|---|---|
| **Consensus** | - - - - - - - - - - - - - - - - - - - - - - - - - - X X - - | |
| TN3 | - - - - - - - - - - - - - - - - - - - - - - - - - - Y G - - | 414 |
| RPP1 | G L H I L A Q K S L I S I E D G N I Y M H T L L E Q F G R E | 566 |
| RPS4 | A V K S L T D K F L I N T C D G R V E M H D L L Y K F S R E | 517 |
| TN2 | - - - - - - - - - - - - - - - - - - - - - - L F R Q I G - - | 358 |
| TN13 | - - - - - - - - - - - - - - - - - - - - - - - - - - - - - - | 466 |
| RBA1 | - - - - - - - - - - - - - - - - - - - - - - - - - - - - - - | 307 |
| TX14 | - - - - - - - - - - - - - - - - - - - - - - - - - - - - - - | 327 |

| | | |
|---|---|---|
| **Consensus** | - - - - - - - - - - - - - - - - - X X X **R** X X - - - - - - - | |
| TN3 | - - - - - - - - - - - - - - - - - - - - - - - - - - - - - - | 414 |
| RPP1 | T S R K Q F I H H G Y T K H Q L L V G E R D I C - - - - - - | 590 |
| RPS4 | V D L K A S N Q D G - - - - - - - S R Q R R L W L H Q H I I | 540 |
| TN2 | - - - - - - - - - - - - - - - - - F R E R D L - - - - - - - | 364 |
| TN13 | - - - - - - - - - - - - - - - - - - - - - - - - - - - - - - | 466 |
| RBA1 | - - - - - - - - - - - - - - - - - P E E R R V A - - - - - - | 314 |
| TX14 | - - - - - - - - - - - - - - - - - - - - - - - - - - - - - - | 327 |

| | | |
|---|---|---|
| **Consensus** | - - - - - - - - - - - - - - - - - - - - - - - - - - - - - - | |
| TN3 | - - - - - - - - - - - - - - - - - - - - - - - - - - - - - - | 414 |
| RPP1 | - - E V L N - - D D T I D S R R F I G I N L D L Y K N V E E | 616 |
| RPS4 | K G G I I N V L Q N K M K A A N V R G I F L D L - S E V E D | 569 |
| TN2 | - - - - - - - - - - - - - - - - - - - - - - - - - - - - - - | 364 |
| TN13 | - - - - - - - - - - - - - - - - - - - - - - - - - - - - - - | 466 |
| RBA1 | - - - - - - - - - - - - - - - - - - - - - - - - - - - - - - | 314 |
| TX14 | - - - - - - - - - - - - - - - - - - - - - - - - - - - - - - | 327 |

| | | |
|---|---|---|
| **Consensus** | - - - - - - - - - - - - - - - - - X X X X X - - - - - - - - | |
| TN3 | - - - - - - - - - - - - - - - - - R V Q S - - - - - - - - - | 418 |
| RPP1 | L N I S E K A L E R I H D F Q F V R I N G K N H - - - - - - | 640 |
| RPS4 | - - - - E T S L D R D H - - - F I N M G N L R Y L K F Y N S | 592 |
| TN2 | - - - - - - - - - - - - - - - - - N V G S E - - - - - - - - | 369 |
| TN13 | - - - - - - - - - - - - - - - - - K L D S E S P - - - - - - | 473 |
| RBA1 | - - - - - - - - - - - - - - - - - - - - - - - - - - - - - - | 314 |
| TX14 | - - - - - - - - - - - - - - - - - - - - - - - - - - - - - - | 327 |

**MDH-like motif**

| | | |
|---|---|---|
| **Consensus** | - - - - - - - - - - - - - - - - - - - - - - - - - - - - - - | |
| TN3 | - - - - - - - - - - - - - - - - - - - - - - - - - - - - - - | 418 |
| RPP1 | - - - - - - A L H E R L Q - - - G L I Y Q S P Q I R S L H W | 661 |
| RPS4 | H C P Q E C K T N N K I N I P D K L K L P L K E V R C L H W | 622 |
| TN2 | - - - - - - - - - - - - - - - - - - - - - - - - - - - - - - | 369 |
| TN13 | - - - - - - R T H R K L - - - - - - - - - - - - - - - - - - | 479 |
| RBA1 | - - - - - - - - - - - - - - - - - - - - - - - - - - - - - - | 314 |
| TX14 | - - - - - - - - - - - - - - - - - - - - - - - - - - - - - - | 327 |

```
Consensus  - - - - - - - - - - - - - - - - - - - - - - - - - - - - - -
TN3        - - - - - - - - - - - - - - - - - - - - - - - - - - - - - -  418
RPP1       K C Y Q N I C L P S T F N S E F L V E L D M S F S K L Q K L  691
RPS4       L K F P L E T L P N D F N P I N L V D L K L P Y S E M E Q L  652
TN2        - - - - - - - - - - - - - - - - - - - - - - - - - - - - - -  369
TN13       - - - - - - - - - - - - - - - - - - - - - - - - - - - - - -  479
RBA1       - - - - - - - - - - - - - - - - - - - - - - - - - - - - - -  314
TX14       - - - - - - - - - - - - - - - - - - - - - - - - - - - - - -  327
```

```
Consensus  - - - - - - - - - - - - - - - - - - - - - - - - - - - - - -
TN3        - - - - - - - - - - - - - - - - - - - - - - - - - - - - - -  418
RPP1       W E G T K Q L R N L K W M D L S Y S S Y L K E L P N L S T A  721
RPS4       W E G D K D T P C L R W V D L N H S S K L C S L S G L S K A  682
TN2        - - - - - - - - - - - - - - - - - - - - - - - - - - - - - -  369
TN13       - - - I N R L R N V K - - - - - - - - - - - - - - - - - - -  487
RBA1       - - - - - - - - - - - - - - - - - - - - - - - - - - - - - -  314
TX14       - - - - - - - - - - - - - - - - - - - - - - - - - - - - - -  327
```

```
Consensus  - - - - - - - - - - - - - - - - - - - - - - - - - - - - - -
TN3        - - - - - - - - - - - - - - - - - - - - - - - - - - - - - -  418
RPP1       T N L E E L K L R N C S S L V E L P S S I E K L T S L Q I L  751
RPS4       E K L Q R L N L E G C T T L K A F P H D M K K M K M L A F L  712
TN2        - - - - - - - - - - - - - - - - - - - - - - - - - - - - - -  369
TN13       - - - - - - - - - - - - - - - - - - - - - Q K M - - - - - -  490
RBA1       - - - - - - - - - - - - - - - - - - - - - - - - - - - - - -  314
TX14       - - - - - - - - - - - - - - - - - - - - - - - - - - - - - -  327
```

```
Consensus  - - - - - - - - - - - - - - - - - - - - - - - - - - - - - -
TN3        - - - - - - - - - - - - - - - - - - - - - - - - - - - - - -  418
RPP1       D L H R C S S L V E L P S F G N A T K L E I L N L E N C S S  781
RPS4       N L K G C T S L E S L - - - - - - - - - - - - - - - - - - -  723
TN2        - - - - - - - - - - - - - - - - - - - - - - - - - - - - - -  369
TN13       - - - - - - - - - - - - - - - - - - - - - - - - - - - - - -  490
RBA1       - - - - - - - - - - - - - - - - - - - - - - - - - - - - - -  314
TX14       - - - - - - - - - - - - - - - - - - - - - - - - - - - - - -  327
```

```
Consensus  - - - - - - - - - - - - - - - - - - - - - - - - - - - - - -
TN3        - - - - - - - - - - - - - - - - - - - - - - - - - - - - - -  418
RPP1       L V K L P P S I N A N N L Q E L S L T N C S R V V E L P A I  811
RPS4       - - - - - P E M N L I S L K T L T L S G C S T F K E F P L I  748
TN2        - - - - - - - - - - - - - - - - - - - - - - - - - - - - - -  369
TN13       - - - - - - - - - - - - - - - - - - - - - - - - - - - - - -  490
RBA1       - - - - - - - - - - - - - - - - - - - - - - - - - - - - - -  314
TX14       - - - - - - - - - - - - - - - - - - - - - - - - - - - - - -  327
```

```
Consensus  - - - - - - - - - - - - - - - - - - - - - - - - - - - - - -
TN3        - - - - - - - - - - - - - - - - - - - - - - - - - - - - - -  418
RPP1       E N A T N L W K L N L L N C S S L I E L P L S I G T A T N L  841
RPS4       S D - - - - - - - - - - - - - - - - - - - - - - - - - - - -  750
TN2        - - - - - - - - - - - - - - - - - - - - - - - - - - - - - -  369
TN13       - - - - - - - - - - - - - - - - - - - - - - - - - - - - - -  490
RBA1       - - - - - - - - - - - - - - - - - - - - - - - - - - - - - -  314
TX14       - - - - - - - - - - - - - - - - - - - - - - - - - - - - - -  327
```

```
Consensus  - - - - - - - - - - - - - - - - - - - - - - - - - - - - L X
TN3        - - - - - - - - - - - - - - - - - - - - - - - - - - - - L C  420
RPP1       K H L D F R G C S S L V K L P S S I G D M T N L E V F Y L S  871
RPS4       - - - - - - - - - - - - - - - - - - - - - - N I E T L Y L D  758
TN2        - - - - - - - - - - - - - - - - - - - - - - - - - - - - L S  371
TN13       - - - - - - - - - - - - - - - - - - - - - - - - - - - - L S  492
RBA1       - - - - - - - - - - - - - - - - - - - - - - - - - - - - L E  316
TX14       - - - - - - - - - - - - - - - - - - - - - - - - - - - - - -  327
```

```
Consensus  X X - - - - - - - - - - - - - - - - - - - - - - - - - - - -
TN3        N L - - - - - - - - - - - - - - - - - - - - - - - - - - - -  422
RPP1       N C S N L V E L P S S I G N L R K L T L L L M R G C S K L E  901
RPS4       G T - A I S Q L P M N M E K L Q R L V V L N M K D C K M L E  787
TN2        S P - - - - - - - - - - - - - - - - - - - - - - - - - - - -  373
TN13       N T - - - - - - - - - - - - - - - - - - - - - - - - - - - -  494
RBA1       A T - - - - - - - - - - - - - - - - - - - - - - - - - - - -  318
TX14       - - - - - - - - - - - - - - - - - - - - - - - - - - - - - -  327
```

```
Consensus  - - - - - - - - - - - - - - - - - - - - - - - - - - - - - -
TN3        - - - - - - - - - - - - - - - - - - - - - - - - - - - - - -  422
RPP1       T L P T N I - N L K S L H T L N L I D C S R L K S F P E I S  930
RPS4       E I P G R V G E L K A L Q E L I L S D C L N L K I F P E I D  817
TN2        - - - - - - - - - - - - - - - - - - - - - - - - - - - - - -  373
TN13       - - - - - - - - - - - - - - - - - - - - - - - - - - - - - -  494
RBA1       - - - - - - - - - - - - - - - - - - - - - - - - - - - - - -  318
TX14       - - - - - - - - - - - - - - - - - - - - - - - - - - - - - -  327
```

```
Consensus  - - - - - - - - - - - - - - - - - - - - - - - - - - - - - -
TN3        - - - - - - - - - - - - - - - - - - - - - - - - - - - - - -  422
RPP1       - T H I K Y L R L I G T A I K E V P L S I M S W S P L A H F  959
RPS4       I S F L N I L L L D G T A I E V M P - - - - - - - - - - - -  835
TN2        - - - - - - - - - - - - - - - - - - - - - - - - - - - - - -  373
TN13       - - - - - - - - - - - - - - - - - - - - - - - - - - - - - -  494
RBA1       - - - - - - - - - - - - - - - - - - - - - - - - - - - - - -  318
TX14       - - - - - - - - - - - - - - - - - - - - - - - - - - - - - -  327
```

```
Consensus  - - - - - - - - - - - - - - - - - - - - - - - - - - - - - -
TN3        - - - - - - - - - - - - - - - - - - - - - - - - - - - - - -  422
RPP1       Q I S Y F E S L K E F P H A L D I I T E L Q L S K D - - I Q  987
RPS4       - - - - - - - - - Q L P S - - - - V Q Y L C L S R N A K I S  852
TN2        - - - - - - - - - - - - - - - - - - - - - - - - - - - - - -  373
TN13       - - - - - - - - - - - - - - - - - - - - - - - - - - - - - -  494
RBA1       - - - - - - - - - - - - - - - - - - - - - - - - - - - - - -  318
TX14       - - - - - - - - - - - - - - - - - - - - - - - - - - - - - -  327
```

```
Consensus  - - - - - - - - - - - - - - - - - - - - - - - - - - - - - -
TN3        - - - - - - - - - - - - - - - - - - - - - - - - - - - - - -  422
RPP1       E V P P W V K R M S R L R A L R L N N C N N L V S L P Q L P  1017
RPS4       C L P V G I S Q L S Q L K W L D L K Y C T S L T S V P E F P  882
TN2        - - - - - - - - - - - - - - - - - - - - - - - - - - - - - -  373
TN13       - - - - - - - - L S R I R - - - - - - - - - - - - - - - - -  499
RBA1       - - - - - - - - - - - - - - - - - K F C - - - - - - - - - -  321
TX14       - - - - - - - - - - - - - - - - - - - - - - - - - - - - - -  327
```

```
Consensus  - - - - - - - - - - - - - - - - - - - - - - - - - - - - - -
TN3        - - - - - - - - - - - - - - - - - - - - - - - - - - - - - -  422
RPP1       D S L A Y L Y A D N C K S L E R L D C C F N N P E I R L Y -  1046
RPS4       P N L Q C L D A H G C S S L K T V - - - - S K P L A R I M P  908
TN2        - - - - - - - - - - - - - - - - - - - - - - - - - - - - - -  373
TN13       - - - - - - - - - - - - - - - - - - - - - - - - - - - - - -  499
RBA1       - - - - - - - - - - - - - - - - - - - - - - - - - - - - - -  321
TX14       - - - - - - - - - - - - - - - - - - - - - - - - - - - - - -  327
```

```
Consensus  - - - - - - - - - - - - - - - - - - - - - - - - - - - - - -
TN3        - - - - - - - - - - - - - - - - - - - - - - - - - - - - - -  422
RPP1       - - - - - - - - - F P K C F K L N Q E A R D L I M H T S T R  1067
RPS4       T E Q N H S T F I F T N C E N L E Q A A K E E I T S Y A Q R  938
TN2        - - - - - - - - - - - - - - - - - - - - - - - - - - - - - -  373
TN13       - - - - - - - - - - - - - - - - - - - - - - - - - - - - - -  499
RBA1       - - - G H A A Y - - - - - - - - - - - - - - - - - - - - - -  326
TX14       - - - - - - - - - - - - - - - - - - - - - - - - - - - - - -  327
```

```
Consensus  - - - - - - - - - - - - - - - - - - - - - - - - - - - - - -
TN3        - - - - - - - - - - - - - - - - - - - - - - - - - - - - - -  422
RPP1       N F A M L - - - - - - - - - - - - - - - - - - - - - P G T Q  1076
RPS4       K C Q L L S Y A R K R Y N G G L V S E S L F S T C F P G C E  968
TN2        - - - - - - - - - - - - - - - - - - - - - - - - - - - - - -  373
TN13       - - - - - - - - - - - - - - - - - - - - - - - - - - - - - -  499
RBA1       - - - - - - - - - - - - - - - - - - - - - - - - - - - - - -  326
TX14       - - - - - - - - - - - - - - - - - - - - - - - - - - - - - -  327
```

```
Consensus  - - - - - X X X X X X X X X X X X X L - - - - X X - - - - -
TN3        - - - - - - - - - - - - - - - - - - - - - - - - - - - - - -  422
RPP1       V P A C F N H R A T S G D S L K I K L K E S P L P - - - - -  1101
RPS4       V P S W F C H E - T V G S E L E V K L - - - - L P H W H D K  993
TN2        - - - - - - - - - - - - - - - - - - - - - - - - - - - - - -  373
TN13       - - - - - K H Q I A S A A A - - - - - - - - - - - - - - - -  508
RBA1       - - - W W N Q T K T T R A R I G K V L - - - - I H F W E K L  349
TX14       - - - - - - R S K S F D V D D E E G L - - - - L Q Q W S R -  346
```

```
Consensus  - - - - - - - - - - - - - - - - - - - - - - - - - - - - - -
TN3        - - - - - - - - - - - - - - - - - - - - - - - - - - - - - -  422
RPP1       - - T T L T F K A C I M L V N E E M S Y D L K S M S V D I V  1129
RPS4       K L A G I A L C A V V S C L D P Q D Q V S R L S V T C T F K  1023
TN2        - - - - - - - - - - - - - - - - - - - - - - - - - - - - - -  373
TN13       - - - - - - - - - - - - - - - - - - - - - - K A A S - - - -  512
RBA1       K - - - - - - - - - - - - - - - - - - - - - - - - - - - - -  350
TX14       - - - - - - - - - - - - - - - - - - - - - - - - - - - - - -  346
```

```
Consensus  - - - - - - - - - - - - - - - - - - - - - - - - - - - - - -
TN3        - - - - - - - - - - - - - - - - - - - - - - - - - - - - - -  422
RPP1       I R D E Q N D L K V Q C T P - - - - S Y H Q C T E I Y V L T  1155
RPS4       V K D E D K S W V A Y T C P V G S W T R H G G G K D K I E L  1053
TN2        - - - - - - - - - - - - - - - - - - - - - - - - - - - - - -  373
TN13       - - - - - - - - - - - - - - - - - - - - - - - - - - - - - -  512
RBA1       - - - - - - - - - - - - - - - - - - - - - - - - - - - - - -  350
TX14       - - - - - - - - - - - - - - - - - - - - - - - - - - - - - -  346
```

```
Consensus  - - - - - - - - - - - - - - - - - - - - - - - - - - - - - -
TN3        - - - - - - - - - - - - - - - - - - - - - - - - - - - - - -  422
RPP1       E H I - - - Y T F - - - - - - - - - E L E V E E V T S T E -  1172
RPS4       D H V F I G Y T S C P H T I K C H E E G N S D E C N P T E A  1083
TN2        - - - - - - - - - - - - - - - - - - - - - - - - - - - - - -  373
TN13       - - - - - - - - - - - - - - - - - - - - - - - - - - - - - -  512
RBA1       - - - - - - - - - - - - - - - - - - - - - - - - - - - - - -  350
TX14       - - - - - - - - - - - - - - - - - - - - - - - - - - - - - -  346
```

```
Consensus  - - - - - - - - - - - - - - - - - - - - - - - - - - - - - -
TN3        - - - - - - - - - - - - - - - - - - - - - - - - - - - - - -  422
RPP1       - - - - - - - - - - - - - - - - - - - - - - - - L V F E - -  1176
RPS4       S L K F T V T G G T S E N G K Y K V L K C G L S L V Y A K D  1113
TN2        - - - - - - - - - - - - - - - - - - - - - - - - - - - - - -  373
TN13       - - - - - - - - - - - - - - - - - - - - - - - - - V Y E - -  515
RBA1       - - - - - - - - - - - - - - - - - - - - - - - - - - - - - -  350
TX14       - - - - - - - - - - - - - - - - - - - - - - - - - - - - - -  346
```

```
Consensus  - - - - - - - - - - - - - - - - X S X X E X X - - - - - - -
TN3        - - - - - - - - - - - - - - - - V S L A D F V - - - - - - -  429
RPP1       - - - - - - - - - - - - - - - F T S V N E S I C K I G - - -  1188
RPS4       K D K N S A L E T K Y D M L I G K S F Q E T S E G V D G R V  1143
TN2        - - - - - - - - - - - - - - - - I S G T E S S - - - - - - -  380
TN13       - - - - - - - - - - - - - - - - T S I K E E V - - - - - - -  522
RBA1       - - - - - - - - - - - - - - - - K K F K D T Y - - - - - - -  357
TX14       - - - - - - - - - - - - - - - - - - - - - - - - - - - - - -  346
```

```
Consensus  - - - - - - - - - - - - - - - - - - - - - - - - - - - - - -
TN3        - - - - - - - - - - - - - - - - - - - - - - - - - - - - - -  429
RPP1       - - - - - - - - - - - - - - - - - - - - - - - - - - - - - -  1188
RPS4       K K T K G K Y V M P V E K N F Q E T T E G V D G R V N K K K  1173
TN2        - - - - - - - - - - - - - - - - - - - - - - - - - - - - - -  380
TN13       - - - - - - - - - - - - - - - - - - - - - - - - - - - - - -  522
RBA1       - - - - - - - - - - - - - - - - - - - - - - - - - - - - - -  357
TX14       - - - - - - - - - - - - - - - - - - - - - - - - - - - - - -  346
```

```
Consensus  - - - - - - - - - - - - X R X X - - - - - - - - - - - - - -
TN3        - - - - - - - - - - - - - - - - - - - - - - - - - - - - - -  429
RPP1       - - - - E C G I L Q R E T R S L R R S S S P D L S - - - P E  1211
RPS4       K T R M D N G R P K K K Q R S G R D D N Q T R M Q V E L Q E  1203
TN2        - - - - - - - - - - - - - - - - - - - - - - - - - - - - - -  380
TN13       - - - - - - - - - - - - - - - - - - - - - - - - - - - - - -  522
RBA1       - - - - - - - - - - - - D R T V R I - - - - - - - - - - - -  363
TX14       - - - - - - - - - - - - S R Y V - - - - - - - - - - - - - -  350
```

```
Consensus  - - - - - - - - - - - - - -
TN3        - - - - - - - - - - - - - -  429
RPP1       S S R V S S C D H C - - - -  1221
RPS4       G N I N S V I M H T V K N F  1217
TN2        - - - - - - - - - - - - - -  380
TN13       D S S A E S L N H - - - - -  531
RBA1       - - - - - - - - - - - - - -  363
TX14       - - - - - - - - - - - - - -  350
```

**Consensus Threshold:** >50%

**Compare to:** the consensus

Amino acids that match the reference are marked with purple highlighting.

**Created:** 8. Nov 2026

**Last Modified:** 8. Nov 2026
