## Supplementary Table for "*Arabidopsis* TIR-NB protein TN3 mediates distal immune responsiveness"

| **3´-cADPR** | | | |
| --- | --- | --- | --- |
| REP1 | | | |
| **Sample Name** | **Area** | **Retention Time** | **Height** |
| **3cADPR_50uM** | 8,04E+05 | 5,8 | 178300 |
| bk | N/A | N/A | N/A |
| RBA1 | N/A | N/A | N/A |
| RBA1 | N/A | N/A | N/A |
| RBA1 | N/A | N/A | N/A |
| EV | N/A | N/A | N/A |
| EV | N/A | N/A | N/A |
| EV | N/A | N/A | N/A |
| $TN3^{WT}$ | N/A | N/A | N/A |
| $TN3^{WT}$ | N/A | N/A | N/A |
| $TN3^{WT}$ | N/A | N/A | N/A |
| $TN3^{E99A}$ | N/A | N/A | N/A |
| $TN3^{E99A}$ | N/A | N/A | N/A |
| $TN3^{E99A}$ | N/A | N/A | N/A |
| $TN3^{WT}$-ΔNBS | 1,17E+03 | 5,8 | 255,1 |
| $TN3^{WT}$-ΔNBS | 9,59E+02 | 5,78 | 169,4 |
| $TN3^{WT}$-ΔNBS | 6,92E+02 | 5,78 | 181,5 |
| $TN3^{E99A}$-ΔNBS | N/A | N/A | N/A |
| $TN3^{E99A}$-ΔNBS | N/A | N/A | N/A |
| $TN3^{E99A}$-ΔNBS | N/A | N/A | N/A |
| RBA1 | N/A | N/A | N/A |
| bk | N/A | N/A | N/A |
| 3cADPR_50uM | 6,15E+05 | 5,81 | 140400 |

| **3´-cADPR** | | | |
| --- | --- | --- | --- |
| REP2 | | | |
| **Sample Name** | **Area** | **Retention Time** | **Height** |
| **3cADPR_50uM** | 9,34E+04 | 5,98 | 25830 |
| bk | N/A | N/A | N/A |
| RBA1 | N/A | N/A | N/A |
| RBA1 | N/A | N/A | N/A |
| RBA1 | N/A | N/A | N/A |
| EV | N/A | N/A | N/A |
| EV | N/A | N/A | N/A |
| EV | N/A | N/A | N/A |
| $TN3^{WT}$ | N/A | N/A | N/A |
| $TN3^{WT}$ | N/A | N/A | N/A |
| $TN3^{WT}$ | N/A | N/A | N/A |
| $TN3^{E99A}$ | N/A | N/A | N/A |
| $TN3^{E99A}$ | N/A | N/A | N/A |
| $TN3^{E99A}$ | N/A | N/A | N/A |
| $TN3^{WT}$-ΔNBS | N/A | N/A | N/A |
| $TN3^{WT}$-ΔNBS | N/A | N/A | N/A |
| $TN3^{WT}$-ΔNBS | N/A | N/A | N/A |
| $TN3^{E99A}$-ΔNBS | N/A | N/A | N/A |
| $TN3^{E99A}$-ΔNBS | N/A | N/A | N/A |
| $TN3^{E99A}$-ΔNBS | N/A | N/A | N/A |
| RBA1 | N/A | N/A | N/A |
| bk | N/A | N/A | N/A |
| 3cADPR_50uM | 1,19E+05 | 5,97 | 32880 |

**Supplementary Table 1**. Tables show the raw LC-MS/MS data for 3´-cADPR detection from samples shown in Figure 2b. N/A: not applicable.

**Supplementary Table 2.** Lines used in this study.

| Name | Species | Full name/Description | Reference |
| --- | --- | --- | --- |
| **Col-0** | *Arabidopsis thaliana* | Wild type, ecotype Columbia-0. | MPIPZ stock |
| **Ws-2** | *Arabidopsis thaliana* | Wild type, ecotype Wassilewskija -2. | MPIPZ stock |
| ***eds1-12*** | *Arabidopsis thaliana* | Col-0 CRISPR/Cas9 deletion mutant | Ordon et al., 2017, PMID: 27579989 |
| ***pad4-1*** | *Arabidopsis thaliana* | Col-0 Polymorphism (4770301) | Jirage et al., 1999, PMID: 10557364 |
| ***sag101-3*** | *Arabidopsis thaliana* | Col-0 *sag101-3* (GABI-Kat 476E10) | Cui et al., 2018<br>PMID: 29842929 |
| ***sadr1-c2*** | *Arabidopsis thaliana* | CRISPR/Cas9 deletion mutant | Jacob et al., 2023<br>PMID: 36893276 |
| ***fls2-17*** | *Arabidopsis thaliana* | Point mutation in FLS2<br>kinase domain. | Gómez-Gómez and Boller, 2000,<br>PMID: 10911994 |
| ***rlp23-1*** | *Arabidopsis thaliana* | Col-0 loss-of-function mutant (T-DNA insertion) | Albert et al., 2015<br>PMID: 27251392 |
| ***a2n3*** | *Arabidopsis thaliana* | Cross between *nrg1.1 nrg1.2* and *adr1 adr1-L1 adr1-L2* quintuple mutant | Lapin et al., 2019<br>PMID: 31311833 |
| ***rps4ab*** | *Arabidopsis thaliana* | Col-0 loss of function mutant<br>(cross between T-DNA insertions) | Saucet et al., 2015<br>PMID: 25744164 |
| ***sid2-1*** | *Arabidopsis thaliana* | Col-0 loss-of-function mutant<br>(EMS) | Wildermuth et al., 2001<br>PMID: 11734859 |
| **YFP-gPAD4$^{WT}$** | *Arabidopsis thaliana* | *pad4-1 /sag101-3* line complemented with pAlligator2 pPAD4::YFP-gPAD4$^{WT}$ | Dongus et al., 2022,<br>PMID: 35324052 |
| **YFP-gPAD4$^{R314A}$** | *Arabidopsis thaliana* | *pad4-1 /sag101-3* line complemented with pAlligator2 pPAD4::YFP-gPAD4$^{R314A}$ | Dongus et al., 2022.<br>PMID: 35324052 |
| **35S::YFP** | *Arabidopsis thaliana* | pAM-PAT StrepII-3xHA-YFP<br>in Col-0 | Lapin et al., 2019<br>PMD: 31311833 |
| **gSAG101-YFP** | *Arabidopsis thaliana* | *pad4-1 /sag101-3* line complemented with pAlligator2 pSAG101:SAG101-YFP | Dongus et al., 2022.<br>PMID: 35324052 |
| ***tn3-1*** | *Arabidopsis thaliana* | CRISPR/Cas9<br>insertion mutant (Cas9 removed) | This study |
| ***tn3-2*** | *Arabidopsis thaliana* | CRISPR/Cas9<br>insertion mutant (Cas9 removed) | This study |
| ***tn3-3*** | *Arabidopsis thaliana* | CRISPR/Cas9<br>insertion mutant (Cas9 removed) | This study |
| **gTN3$^{WT}$-YFP** | *Arabidopsis thaliana* | *tn3-1* line complemented with pTN3::TN3$^{WT}$-YFP | This study |
| **gTN3$^{E99A}$-YFP** | *Arabidopsis thaliana* | *tn3-1* line complemented with pTN3::TN3$^{E99A}$-YFP | This study |
| **gTN3$^{C96A}$-YFP** | *Arabidopsis thaliana* | *tn3-1* line complemented with pTN3::TN3$^{C96A}$-YFP | This study |
| **Wild type (WT)** | *Nicotiana benthamiana* | MPIPZ stock | Lapin et al., 2019<br>PMD: 31311833 |
| ***eds1a*** | *Nicotiana benthamiana* | CRISPR/Cas9 deletion mutant | Ordon et al., 2017<br>PMID: 27579989 |
| ***pad4*** | *Nicotiana benthamiana* | CRISPR/Cas9 deletion mutant | Ordon et al.,2017<br>PMID: 27579989 |
| ***sag101ab*** | *Nicotiana benthamiana* | CRISPR/Cas9 deletion mutant | Gantner et al., 2019<br>PMID: 31266900 |
| ***epss*** | *Nicotiana benthamiana* | Cross between *eds1a* and *pad4 sag101a sag101b* mutants | Gantner et al., 2019<br>PMID: 31266900 |

**Supplementary Table 3. Primers used in this study.**

| Name | Sequence (5´-3´) | Orientation |
| --- | --- | --- |
| qPCR_UBQ5_fw | GTTAAGCTCGCTGTTCTTCAGT | forward |
| qPCR_UBQ5_rv | TCAAGCTTCAACTCCTTCTTTC | reverse |
| qPCR_TN3_fw | TCAAGTGGTATGGTCCTGGA | forward |
| qPCR_TN3_rv | GCCGACCCCAAAACATGTAG | reverse |
| qPCR_TX14_fw | CGATACACCAGAAGTTTCGACG | forward |
| qPCR_TX14_rv | GTCGTCATCTTCATCGTCG | reverse |
| qPCR_TNL_fw | CTGATGATACAGGCAGTAGAAGTG | forward |
| qPCR_TNL_rv | CTGAAGATTAGACATTCCTCGG | reverse |
| qPCR_RMG1_fw | CTCAAAATTGGGACAATGAAGC | forward |
| qPCR_RMG1_rv | TCCATCTTTGCAATGTGAGC | reverse |
| qPCR_SADR1_fw | GGCGCTTTTGGTTACACGTT | forward |
| qPCR_SADR1_rv | CGCCTTCATCGCTCATTTCG | reverse |
| qPCR_SADR1_P1_fw | ACCAGCCGCTTGTCCATAAA | forward |
| qPCR_SADR1_P1_rv | GCAGTTTCCTGTCGTCCTCA | reverse |
| TOPO_cTN3_fw | CACCATGGCTGCATCTACTTCTTC | forward |
| TOPO_cTN3_rv | TACAAAATCAGCCAGAGACAC | reverse |
| SDM_E99A_fw | CGAGCTGGTGTCTTGATGCCCTATTGGAGATTTTAAAC | forward |
| SDM_E99A_rv | GTTTAAAATCTCCAATAGGGCATCAAGACACCAGCTCG | reverse |
| SDM_C96A_fw | CTATGCTTCATCGAGCTGGGCCCTTGATGAGCTATTGGAG | forward |
| SDM_C96A_rv | CTCCAATAGCTCATCAAGGGCCCAGCTCGATGAAGCATAG | reverse |
| pUC19_TN3_fw | CAGGCTCCGCGGCCGCCACCATGGCTGCATCTACTTCTTC | forward |
| pUC19_TN3_rv | AAAGCTGGGTCGGCGCGCCCTACAAAATCAGCCAGAGACA | reverse |
| UBQ_TN3$^{TIR}$_fw | GAGTTTTTCTGATTAACAGGATGGCTGCATCTACTTCTTC | forward |
| UBQ_TN3$^{TIR}$_rv | CCGTCATGGTCCTTATAATCAGCATTCAGTTTTTCTGAGA | reverse |
| pUC19_RBA1$^{TIR}$_fw | CAGGCTCCGCGGCCGCCACCATGACTTCTGTTTCTCCTAG | forward |
| pUC19_RBA1$^{TIR}$_rv | AAAGCTGGGTCGGCGCGCCCACAGTTAACACAATGATGAT | reverse |
| CRISPR_gRNA1_TN3_fw | ATTGCCTTGCCCCTACTCTCACGC | forward |
| CRISPR_gRNA1_TN3_rv | AAACGCGTGAGAGTAGGGGCAAGG | reverse |
| CRISPR_gRNA2_fw | ATTGCTAATCGCCTGCGTGAGAGT | forward |
| CRISPR_gRNA2_rv | AAACACTCTCACGCAGGCGATTAG | reverse |
| qPCR_FMO1_fw | GTTCGTGGTTGTGTGTACCG | forward |
| qPCR_FMO1_rv | TGTGCAAGCTTTTCCTCCTT | reverse |
| qPCR_PR1_fw | TTCTTCCCTCGAAAGCTCAA | forward |
| qPCR_PR1_rv | AAGGCCCACCAGAGTGTATG | reverse |
| qPCR_CBP60g_fw | GGCGAGAAGTGAAGCTTTTG | forward |
| qPCR_CBP60g_rv | GCGAAAATCCTTGACGGTTA | reverse |
| qPCR_EF1a_fw | GAGGCAGACTGTTGCAGTCG | forward |
| qPCR_EF1a_rv | TCACTTCGCACCCTTCTTGA | reverse |
| qPCR_PR1_EDF6_fw | CGCTGCGAACACGTGCAATG | forward |
| qPCR_PR1_EDF6_rv | CCACGAGGATCATAGTTGCAAC | reverse |
| qPCR_FRK1_EDF6_fw | AAGAGTTTCGAGCAGAGGTTGAC | forward |
| qPCR_FRK1_EDF6_rv | CCAACAAGAGAAGTCAGGTTCGTG | reverse |
| qPCR_PAD3_EDF6_fw | CGAGCATCTTAAGCCTGGAA | forward |
| qPCR_PAD3_EDF6_rv | ACTCCACCAATCCCTGCTAC | reverse |
| TOPO_gTN3_fw | CACCTGGTGATGGAGTGATGGAGT | forward |
| TOPO_gTN3_rv | TACAAAATCAGCCAGAGACAC | reverse |
